# LMM-eGene: A unified and efficient linear mixed model framework for eGene identification

**DOI:** 10.64898/2026.12.24.776706

**Authors:** Junlin Zou, Chuanxin Mo, Tianfu Xu, Xiaolei Liu, Zhenyu Jia, Shizhong Xu

## Abstract

Identifying genes whose expression is associated with local genetic variation (eGenes) is challenging when observations are correlated. Here we present LMM-eGene, a unified linear mixed model framework for genome-wide eGene identification. LMM-eGene estimates variance components once per gene and uses covariance weighted partial correlations to test *cis*-SNP associations. To accelerate computation, it uses subject level summaries for random intercepts, eigen decomposition of the kinship matrix for related individuals and the Woodbury identity for low rank random effects. It pools permutation statistics across genes to estimate the gene level false discovery rate. In simulations, LMM-eGene detected more true eGenes than FastQTL and was generally faster. Applications to OneK1K single cell expression data, RatGTEx liver expression data and GEUVADIS lymphoblastoid cell expression data demonstrate its utility for efficient genome-wide eGene identification across diverse biological contexts and dependence structures. LMM-eGene is also freely available as an interactive web application.

## Introduction

Genome-wide association studies (GWAS) have identified many loci associated with complex traits^1,2^. Determining which genes at these loci are under local genetic regulation can help prioritize candidates for functional follow up^3,4^. *Cis* expression quantitative trait locus (*cis*-eQTL) mapping addresses this question by testing associations between gene expression and nearby genetic variants^3–5^. The unit of discovery in eGene analysis is the gene^6–8^. A *cis*-eGene is identified when there is significant evidence that its expression is associated with at least one variant in its *cis*-window^3,8^. Because each window contains multiple variants that may be correlated through linkage disequilibrium, eGene discovery requires accounting for the search across variants within each window and for multiple testing across genes^6–9^.

Modern eQTL studies increasingly involve complex dependencies that violate the assumptions of ordinary linear models^10,11^. In single cell studies, multiple cells are sampled from the same subject, leading to correlated cell level expression measurements while genotypes are shared at the subject level^12–14^. In population-based studies, individuals may be related through family structure or population structure, requiring correction by kinship or genomic relationship matrices^15,16^. In other high dimensional molecular studies, low rank random effects may arise from repeated measures, shared environments or other structured sources of correlation^10,17^. Ignoring these dependencies can lead to miscalibrated test statistics, inflated false discoveries, or reduced statistical power^10,11,14,16^.

Linear mixed models (LMM) provide a principled framework for modeling such dependence^10,15^. A subject random intercept can account for nested single cell observations^11,13,14^, a kinship random effect can account for related individuals in GWAS studies^15,18^, and a general low rank random effect can represent broader structured correlation^17,19^. However, direct mixed model fitting is computationally expensive^18–21^. Genome scale eGene detection requires testing many *cis*-SNPs for each gene, often across tens of thousands of genes and millions of variants^3,8,13,16^. Fitting a full LMM and re-estimating components for every SNP-gene pair is therefore computationally impractical^13,16,18,20^.

Existing eGene tools address part of this problem, but many rely on ordinary linear models^6,8,22^. For example, FastQTL^6^ uses linear regression to test for associations between gene expression and nearby variants. These methods have enabled large scale eGene detection, but they do not provide a unified mixed model framework that can handle nested single cell observations, related individuals, and general low rank random effects under the same testing principle^14,16,23^. Conversely, general LMM software can flexibly model random effects, but is too slow for routine genome scale *cis*-eGene scanning^13,14,24^.

Here, we propose a unified and computationally efficient linear mixed model framework for eGene identification (LMM-eGene) across diverse random effect structures. The key innovation is to formulate SNP level association testing as an LMM adjusted partial correlation, providing a common statistical representation that accommodates both fixed effects and structured dependencies among observations. Following the null model-based variance component estimation strategy, the covariance structure is estimated once per gene and subsequently reused across all *cis*-SNP tests. Under this formulation, association testing is reduced to a set of covariance weighted inner products, eliminating the need for repeated mixed model fitting or explicit construction of large projection matrices. By exploiting the mathematical properties of different random effect structures, we develop structure specific computational strategies based on subject level aggregation, eigen decomposition, and the Woodbury matrix identity for nested single cell observations, kinship related individuals, and general low rank random effects, respectively. This unified statistical formulation, combined with structure specific computational acceleration, enables efficient genome scale eGene identification while preserving the ability of LMMs to account for complex correlation structures. To facilitate broad adoption, we also provide an interactive web server that enables researchers to perform LMM-eGene analyses through a graphical user interface.

## Results

### Overview of the unified and efficient linear mixed model framework for eGene identification

The analytical workflow consists of three main stages: gene specific null model estimation, fast *cis*-SNP association scanning, and gene level discovery. The input data include gene expression, *cis*-genotypes, fixed effect covariates, and a random effect structure representing dependence among observations (**Fig. 1a and Supplementary Methods, Section 1.1**). For each gene, variance components are estimated once under the null model, using a residual analysis of variance (ANOVA) approximation for subject random intercepts or covariate projected moment equations^25^ for kinship and low rank random effects (**Fig. 1b and Supplementary Methods, Section 1.2**). The resulting variance component ratio is held fixed for all *cis*-SNP tests of that gene.

**Fig. 1:**
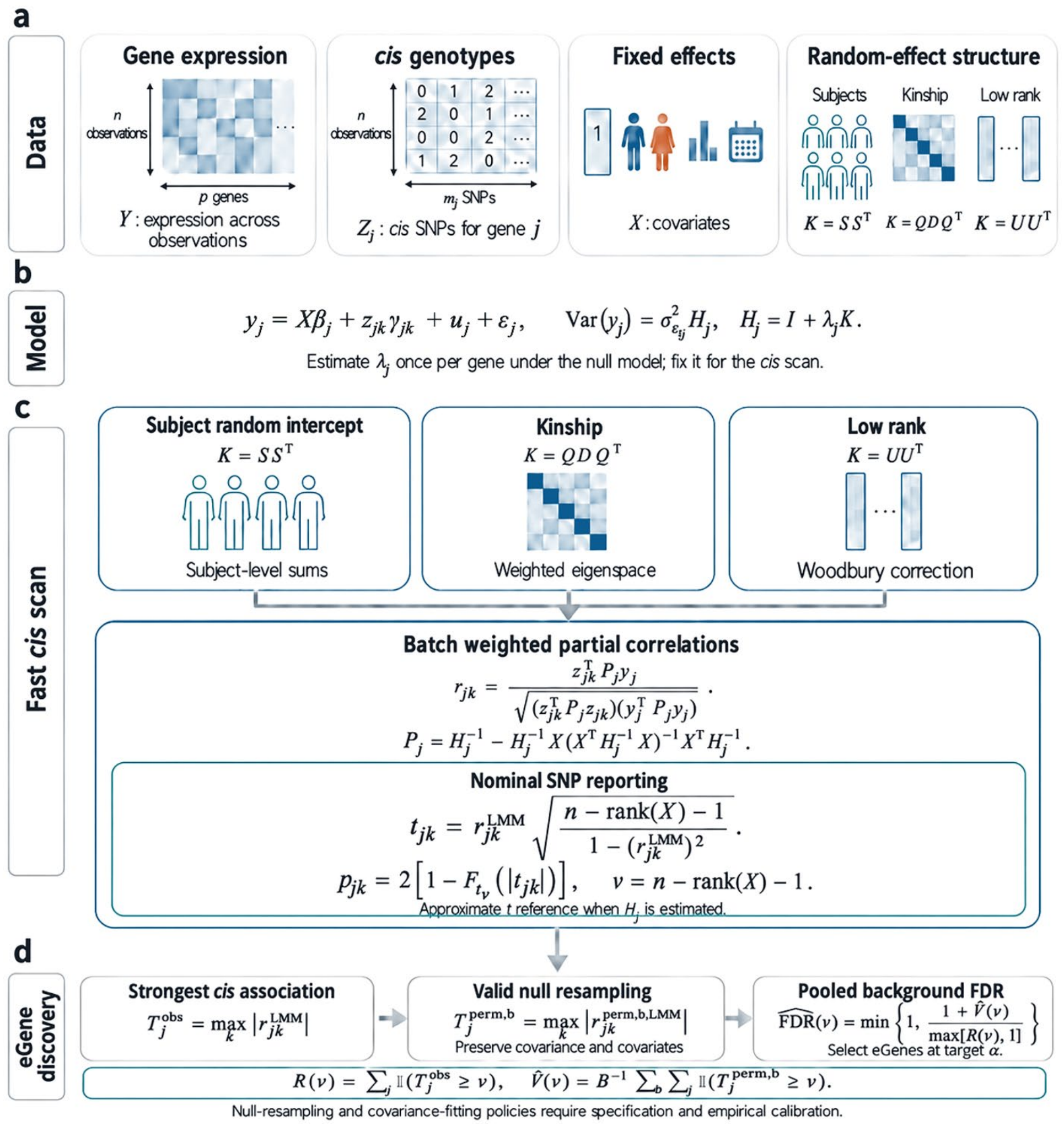
Overview of the unified and efficient linear mixed model framework for eGene identification. **a, Input data and random effect structures**. The framework integrates gene expression measurements, *cis*-SNP genotypes, fixed effect covariates, and three random effect structures: subject random intercepts, kinship effects, and low rank random effects, represented by *SS*^*T*^, *QDQ*^T^, and *UU*^*T*^, respectively. **b, Unified linear mixed model**. Gene expression is modeled using fixed effects, *cis*-SNP effects, and random effects. Variance components are estimated once per gene under the null model using a residual ANOVA approximation for subject random intercepts or covariate projected moment equations for kinship and low rank models. The estimated variance component ratio is held fixed throughout the *cis*-SNP scan. **c, Fast LMM adjusted association scanning**. Three structure specific computational strategies are employed: subject level summary statistics, eigen decomposition of the kinship matrix, and Woodbury based low rank computation. These approaches enable efficient batch calculation of covariance weighted partial correlations without explicitly constructing large projection matrices. SNP level associations are evaluated using approximate t tests. **d, Gene level eGene identification**. The maximum absolute LMM adjusted partial correlation across *cis*-SNPs defines the gene level association statistic. Background statistics are generated by permuting complete *cis*-genotype configurations under specified exchangeability conditions while retaining the *cis*-SNP dependence structure. Observed and background statistics are pooled across genes to estimate the background based false discovery rate (FDR), which is used to select significant eGenes at a specified threshold.

In the association scanning stage, fixed effect adjusted, covariance weighted inner products are used to calculate LMM adjusted partial correlations without repeatedly fitting the mixed model (**Fig. 1c and Supplementary Methods, Sections 1.3**). All *cis*-SNPs for each gene are processed in batches, and their partial correlations are converted into approximate t statistics for nominal SNP level association testing (**Supplementary Methods, Section 1.4**). Three structure specific computational strategies are implemented: subject level summary statistics for repeated observations, eigen decomposition for kinship covariance matrices, and Woodbury based low dimensional computation for low rank random effects (**Supplementary Methods, Sections 2**). Although these strategies differ computationally, they produce the same form of association statistic.

For eGene identification, the maximum absolute LMM adjusted partial correlation across *cis*-SNPs is used as the gene level association statistic (**Fig. 1d**). Background statistics are generated through genotype reassignment under specified exchangeability conditions, using the same gene specific covariance parameters as the observed scan. Observed and background statistics are then aggregated across genes to estimate a pooled background based false discovery rate, which is used to select significant eGenes (**Supplementary Methods, Section 3**). The statistical calibration of this procedure and the computational performance of the framework are evaluated in the following sections.

### Comparative performance of LMM-eGene and FastQTL in simulations

We compared LMM-eGene with FastQTL^6^ across 18 simulation configurations representing three random effect structures: subject random intercepts, kinship effects and low rank random effects. Each configuration comprised 6,000 genes, including 600 true eGenes equally distributed among weak, moderate and strong genetic effects. Sample sizes ranged from 10,000 to 60,000 cells from 500 donors in the subject random intercept setting, from 400 to 900 individuals in the kinship setting and from 1,000 to 6,000 individuals in the low rank setting.

To compare detection sensitivity at matched false positive counts, we evaluated the number of true eGenes identified by each method (**Fig. 2a**). The most pronounced improvements were observed for moderate genetic effects. Among 200 true eGenes with moderate effects, LMM-eGene identified an average of 134.8, 103.3 and 91.2 genes across the three settings, compared with 64.2, 90.3 and 14.7 for FastQTL, respectively. For strong genetic effects, LMM-eGene recovered all 200 true eGenes in the subject random intercept setting and identified an average of 187.5 and 184.0 in the kinship and low rank settings, respectively. Detection remained limited for weak genetic effects with both methods. LMM-eGene exhibited shorter elapsed times than FastQTL in 17 of the 18 simulation configurations (**Fig. 2b**, measured on a server equipped with four 2.10 GHz Intel Xeon Gold 6230 processors, 80 physical cores and 1 TiB of RAM). In the subject random intercept setting, increasing the number of cells from 10,000 to 60,000 while holding the number of donors constant resulted in relatively modest changes in runtime. LMM-eGene required 4.34–5.36 min, compared with 12.92–13.82 min for FastQTL. In the kinship setting, the runtime of LMM-eGene increased from 31.83 to 92.53 min as the sample size increased from 400 to 900 individuals, with computational costs broadly comparable to those of FastQTL at larger sample sizes. In the low rank setting, LMM-eGene consistently required less time than FastQTL, achieving 2.68–3.30-fold speedups across the six sample sizes. At 6,000 individuals, LMM-eGene completed the analysis in 52.12 min, compared with 153.83 min for FastQTL.

**Fig. 2:**
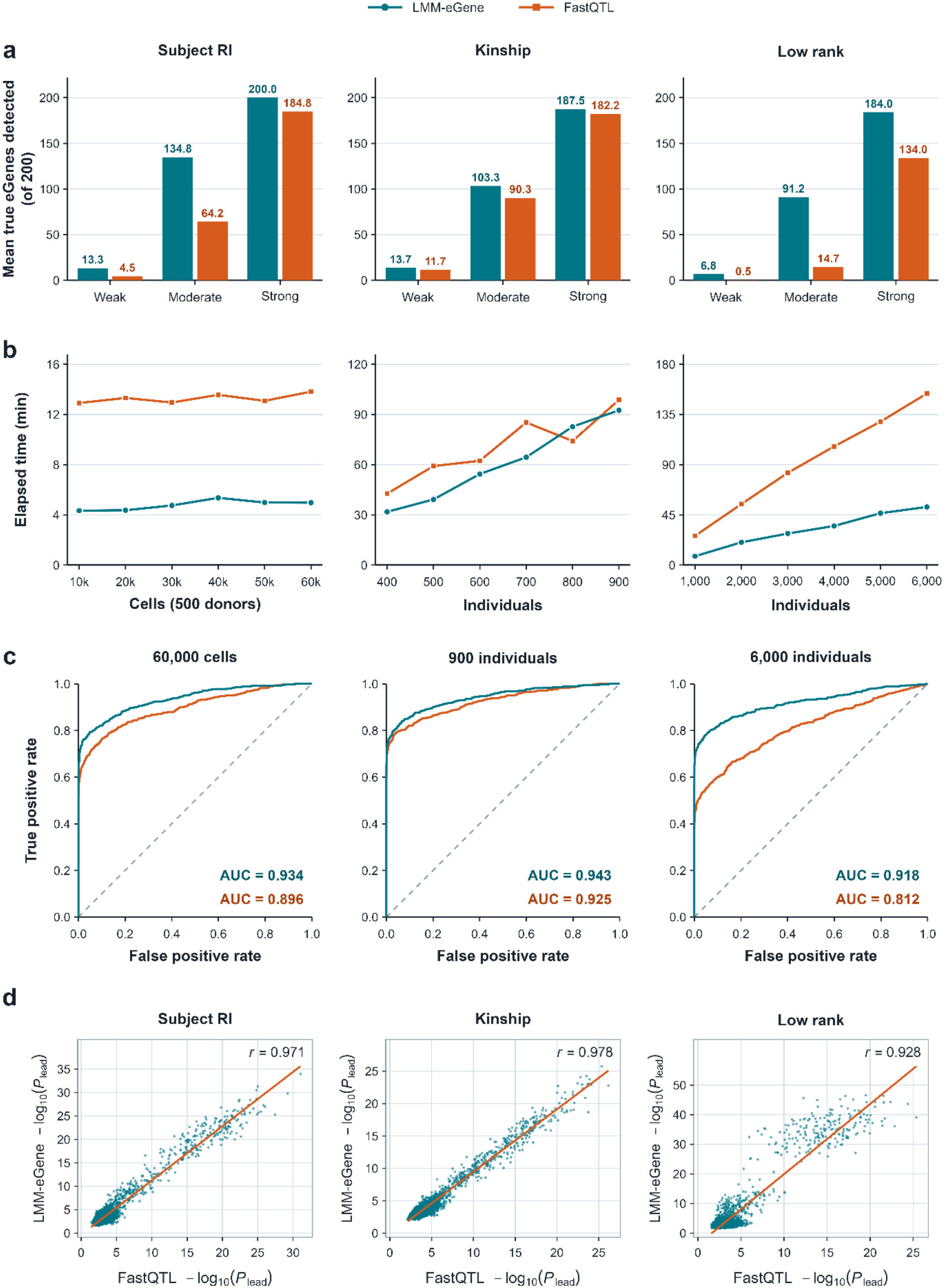
Detection sensitivity and computational performance of LMM-eGene and FastQTL in simulations. **a, Detection of true eGenes across genetic effect sizes**. Mean numbers of true eGenes identified among 200 genes in each effect size category (weak, moderate and strong), averaged across six sample sizes for each random effect structure. **b, Computational performance across sample sizes**. Elapsed time for LMM-eGene and FastQTL as a function of the number of cells or individuals. The subject random intercept setting comprised 10,000–60,000 cells from 500 donors, whereas the kinship and low rank settings comprised 400–900 and 1,000–6,000 individuals, respectively. **c, Discrimination between true eGenes and null genes**. Receiver operating characteristic (ROC) curves at the largest sample size for each random effect structure. Each curve was constructed using 600 true eGenes and 5,400 null genes. Gray dashed lines indicate random classification. Areas under the ROC curves (AUCs) are shown for both methods. **d, Concordance of nominal lead *cis*-SNP association signals**. Comparison of −log_10_ *P* values between FastQTL and LMM-eGene at the largest sample size in each setting. Each point represents one of the 6,000 tested genes, with the lead SNP selected independently by each method. Orange lines indicate ordinary least squares regression fits, and *r* denotes the Pearson correlation coefficient.

We further evaluated the ability of the two methods to distinguish true eGenes using receiver operating characteristic (ROC) curves at the largest sample size in each setting (**Fig. 2c**). LMM-eGene achieved areas under the ROC curve (AUCs) of 0.934, 0.943 and 0.918 in the subject random intercept, kinship and low rank settings, respectively, compared with 0.896, 0.925 and 0.812 for FastQTL. The greatest improvement was observed in the low rank setting, where the AUC increased by 0.106. Despite differences in detection performance, nominal lead *cis*-SNP association signals were strongly correlated between the two methods (**Fig. 2d**). Across all 6,000 tested genes, Pearson correlations between the −log_10_(*P*) were 0.971, 0.978 and 0.928 in the subject random intercept, kinship and low rank settings, respectively. The low rank setting exhibited the greatest dispersion between methods, with a subset of genes showing substantially stronger nominal association signals under LMM-eGene. Together, these results indicate that LMM-eGene improved the detection of true eGenes at matched false positive counts across the three simulated dependence structures. LMM-eGene also exhibited shorter elapsed times in most simulation configurations.

### Applications of the unified and efficient linear mixed model framework to three real world eGene datasets

We applied LMM-eGene to three datasets representing distinct random effect structures: OneK1K single cell expression data^26^ analyzed with subject random intercepts, RatGTEx liver expression data from 411 male heterogeneous stock rats^27^ analyzed with kinship effects, and GEUVADIS expression data^28^ analyzed with low rank random effects. The datasets differed in sample size, biological context, dependence structure, and the number of tested *cis*-SNP–gene pairs. For each dataset, we compared the observed gene level association statistics with a pooled null background constructed from 20 genotype permutations per gene. We identified eGenes at an estimated gene level *q* value of 0.05, examined the genomic distribution of the lead *cis*-association signals, and performed functional enrichment analysis of the selected eGenes.

### Single cell eGene identification in OneK1K

We applied LMM-eGene to the CD4 naïve and central memory T cell population (CD4 NC) from OneK1K^26^. The analyzed subset comprised 463,496 cells from 980 donors (**Fig. 3a**). The subject random intercept accounted for dependence among cells from the same donor while retaining cell level expression measurements. We used donor level sums to compute covariance adjusted inner products without explicitly forming or inverting the full cell level covariance matrix. We tested 13,989,267 *cis*-SNP–gene pairs across 3,789 genes, restricting candidate SNPs to within ±1 Mb of each gene’s reference coordinate in the original OneK1K QTL analysis.

**Fig. 3:**
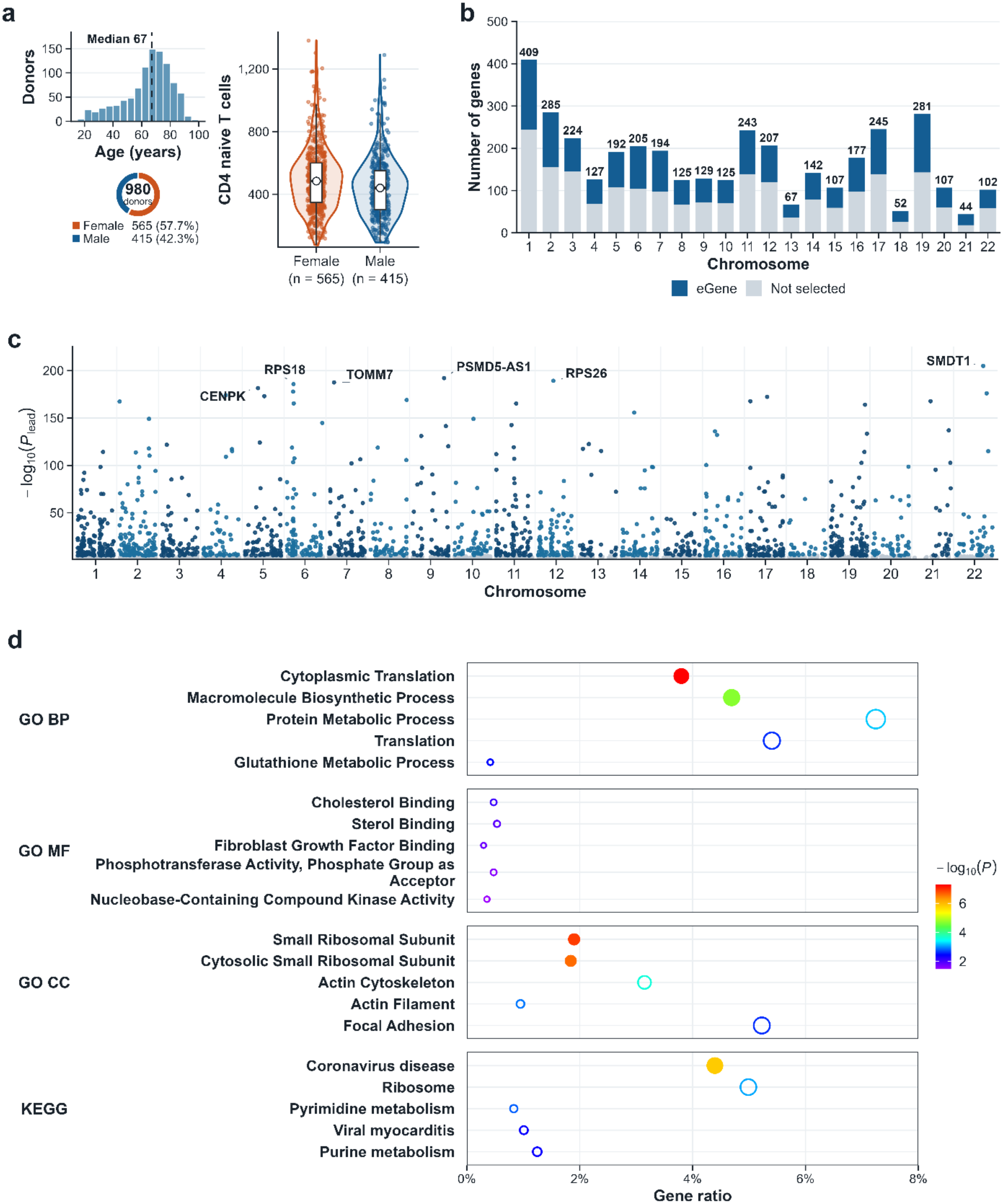
Single cell eGene identification in OneK1K using LMM-eGene. **a, Donor and cell characteristics**. The analysis included 463,496 cells from 980 donors. The histogram shows donor age, with a dashed line marking the median of 67 years. The donut chart shows the sex distribution: 565 female donors (57.7%) and 415 male donors (42.3%). Violin plots show the number of CD4 NC cells per donor, stratified by sex. **b, Chromosomal distribution of eGenes**. Of the 3,789 genes tested across autosomes 1–22, 1,685 were selected as eGenes at an estimated gene level *q* value ≤ 0.05. Blue segments indicate selected eGenes, gray segments indicate genes not selected, and numbers above the bars indicate the total number of tested genes per chromosome. **c, Genomic distribution of lead *cis* associations**. Each point represents one gene, plotted at the position of its lead *cis*-SNP against the negative base-10 logarithm of its nominal association *P* value. Chromosomes are displayed as equal width blocks, with lead SNP positions scaled within each chromosome. **d, Functional enrichment of selected eGenes**. Exploratory Gene Ontology (GO) and Kyoto Encyclopedia of Genes and Genomes (KEGG) enrichment analyses used tested genes with harmonized identifiers as the background. For each GO category and for KEGG, the five terms with the smallest nominal enrichment *P* values were displayed among those with *P* < 0.05 and at least three overlapping eGenes. The gene ratio is the overlap count divided by the mapped foreground size. Bubble area indicates the overlap count, and color represents −log_10_(*P*).

At an estimated gene level *q* value ≤ 0.05, we identified 1,685 eGenes (44.5%), distributed across all 22 autosomes (**Fig. 3b**). The strongest nominal *cis* association was observed for *SMDT1* on chromosome 22 (lead SNP *P* = 1.29 × 10^-205^). Other eGenes with strong nominal *cis* signals included *PSMD5-AS1, RPS26, TOMM7, RPS18*, and *CENPK* (**Fig. 3c**). These nominal *P* values describe individual SNP–gene associations. For each gene, the strongest *cis*-association signal, corresponding to the smallest nominal *P* value, was further evaluated against the pooled permutation background to estimate the gene level *q* value.

To assess whether the identified eGenes were enriched for specific biological functions or pathways, we used the tested genes with harmonized identifiers as the background for functional enrichment analysis. The results highlighted cytoplasmic translation, macromolecule biosynthesis, and the small ribosomal subunit (**Fig. 3d**). The translation and ribosomal terms point to protein synthesis, which supports cellular maintenance and can be adjusted in response to stimulation. In human naïve CD4 T cells, translational regulation contributes to metabolic remodeling during the transition from quiescence to activation^29^. These findings link a subset of the identified eGenes to processes relevant to CD4 T cell biology.

### Kinship adjusted eGene identification in RatGTEx

We applied LMM**-**eGene to liver expression data from 411 male heterogeneous stock rats in RatGTEx^27^ (**Fig. 4a**). The model included an intercept, five genotype principal components, and 20 expression principal components as fixed effects. We used the eigen decomposition of the kinship matrix to compute covariance adjusted inner products by diagonal weighting, avoiding explicit inversion of the full covariance matrix for each gene. We tested 80,515,293 *cis*-SNP–gene pairs across 20,596 genes, restricting candidate SNPs to within ±1 Mb of each gene’s transcription start site.

**Fig. 4:**
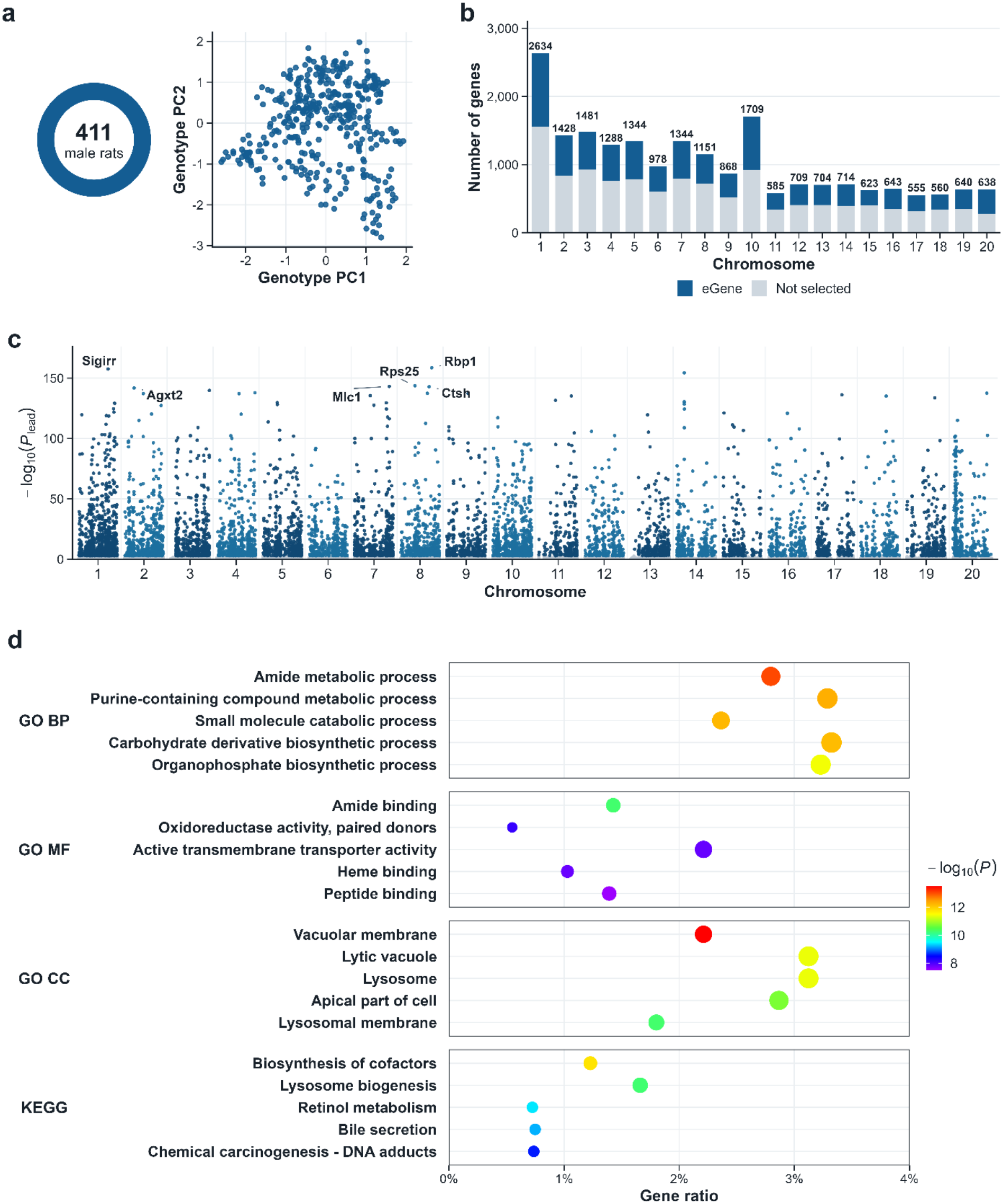
kinship adjusted eGene identification of RatGTEx liver using LMM-eGene. **a, Sample characteristics**. The donut chart shows the sample composition: all 411 analyzed rats were male. The scatterplot shows the first two genotype principal components, with one point per rat. **b, Chromosomal distribution of eGenes**. Of the 20,596 genes successfully tested across rat autosomes 1–20, 8,563 were identified as eGenes at an estimated gene level *q* value ≤ 0.05. Blue segments indicate eGenes, gray segments indicate genes not selected, and numbers above the bars indicate the total number of tested genes per chromosome. **c, Genomic distribution of lead *cis* associations**. Each point represents one gene, plotted at the position of its lead *cis*-SNP against −log_10_(*P*), where *P* is the nominal SNP level association *P* value. Chromosomes are displayed as equal width blocks, with positions scaled within each chromosome’s observed lead SNP range. **d, Functional enrichment of selected eGenes**. GO and KEGG enrichment analyses used rat specific annotations. The five terms with the smallest nominal enrichment *P* values are shown for each GO category and for KEGG, among terms with *P* < 0.05 and at least three overlapping eGenes. The gene ratio is the overlap count divided by the mapped foreground size. Bubble area indicates the overlap count, and color represents −log_10_(*P*).

Using the original pooled permutation background constructed from 20 genotype permutations per gene, we identified 8,563 eGenes (41.6%) at an estimated gene level *q* value ≤ 0.05. The eGenes were distributed across all 20 autosomes (**Fig. 4b**), with strong nominal lead *cis* associations at *Rbp1, Sigirr*, and *Rps25* (**Fig. 4c**). These nominal SNP level signals describe individual associations; eGene status was determined by the gene level *q* value threshold.

To assess whether the identified eGenes were enriched for functions relevant to the liver, we performed functional enrichment analysis using tested genes with harmonized identifiers as the background. The results highlighted small molecule metabolism, oxidoreductase activity, lysosomal components, and pathways related to retinol metabolism and bile secretion (**Fig. 4d**). The bile secretion term is relevant to a specialized function of hepatocytes^30^, while the lysosomal terms point to intracellular degradation and recycling, processes that contribute to hepatic lipid homeostasis^31^.

### Low rank mixed model analysis of eGenes in GEUVADIS

We applied LMM**-**eGene to lymphoblastoid cell line expression data from 421 GEUVADIS donors^28^ (**Fig. 5a**). The model included an intercept, sex, population, and the number of technical replicates as fixed effects. We used the Woodbury identity to compute covariance adjusted inner products without explicitly inverting a full covariance matrix for each gene. Restricting candidate SNPs to within ±1 Mb of the gene coordinates provided in the GEUVADIS expression files, we tested 71,841,690 *cis*-SNP–gene pairs across 15,501 genes.

**Fig. 5:**
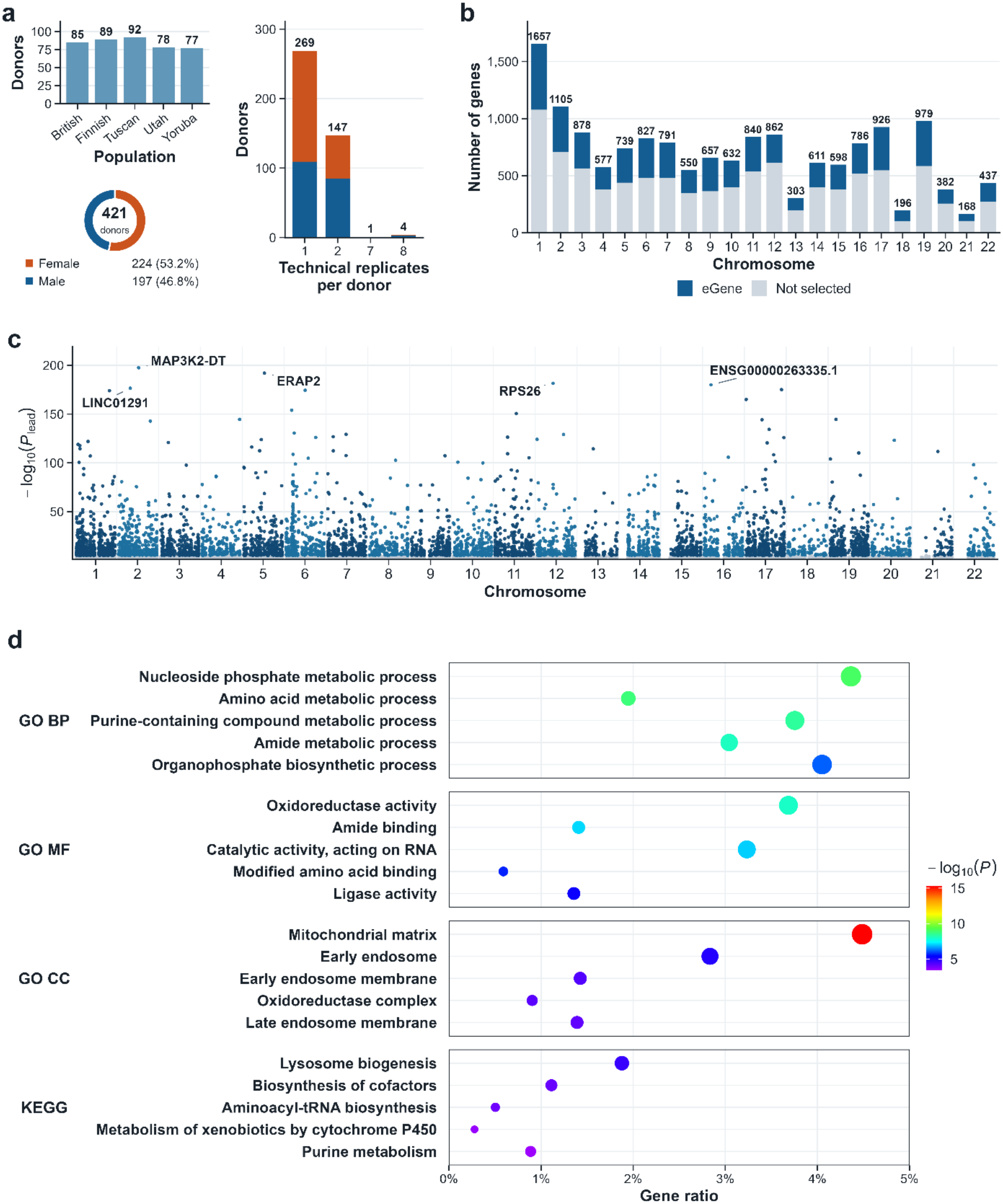
Low rank mixed model analysis of eGenes in GEUVADIS using LMM-eGene. **a, Donor characteristics**. The analysis included 421 donors from five populations: British (85), Finnish (89), Tuscan (92), Utah (78), and Yoruba (77). The donut chart shows the sex distribution: 224 female donors (53.2%) and 197 male donors (46.8%). The stacked bars show the number of technical replicates per donor, stratified by sex. Technical replicates were combined within donors and were not treated as independent biological samples. **b, Chromosomal distribution of eGenes**. Of the 15,501 genes tested across autosomes 1–22, 5,752 were identified as eGenes at an estimated gene level *q* value ≤ 0.05. Blue segments indicate eGenes, gray segments indicate genes not selected, and numbers above the bars indicate the total number of tested genes per chromosome. **c, Genomic distribution of lead *cis* associations**. Each point represents one gene, plotted at the position of its lead *cis*-SNP against −log_10_(*P*), where *P* is the nominal SNP-level association *P* value. Chromosomes are shown as equal width blocks, with lead SNP positions scaled within each chromosome. Blue points indicate eGenes and gray points indicate genes not selected. Selected eGenes with strong nominal *cis* associations are labeled. **d, Functional enrichment of selected eGenes**. GO and KEGG enrichment analyses used 5,752 eGenes as the foreground. For each GO category and for KEGG, the five terms with the smallest nominal enrichment *P* values are shown among those with *P* < 0.05 and at least three overlapping eGenes. The gene ratio is the number of overlapping eGenes divided by the foreground size. Bubble area indicates the overlap count, and color represents −log_10_(*P*).

Using a pooled background constructed from 20 genotype permutations per gene, we identified 5,752 eGenes (37.1%) at an estimated gene level *q* value ≤ 0.05. These eGenes were distributed across all 22 autosomes (**Fig. 5b**). Strong nominal *cis* associations were observed for *MAP3K2-DT, ERAP2, RPS26*, and *LINC01291* (**Fig. 5c**). Nominal *P* values describe individual SNP–gene associations, whereas eGene status was determined using the gene level *q* value threshold.

To examine the biological functions represented among the identified eGenes, we performed GO and KEGG enrichment analyses. The results highlighted nucleoside phosphate and purine-containing compound metabolism, oxidoreductase activity, catalytic activity acting on RNA, and the mitochondrial matrix (**Fig. 5d**). These terms point to nucleotide turnover, RNA-related functions, and cellular metabolism. In particular, the mitochondrial matrix contains enzymes central to oxidative metabolism^32^.

Together, the OneK1K, RatGTEx and GEUVADIS applications demonstrate that a unified framework can identify eGenes under three distinct random effect structures. The identified eGenes exhibited functional enrichment consistent with the biological characteristics of the corresponding tissues and cell types, highlighting the biological relevance of the detected associations.

### Comparison of LMM-eGene and FastQTL across three real world datasets

We compared eGene discovery by LMM-eGene and FastQTL among genes tested by both methods in OneK1K, RatGTEx, and GEUVADIS. At each method’s estimated gene level *q* value threshold of 0.05, the two methods jointly identified 1,631, 8,556, and 2,973 eGenes in OneK1K, RatGTEx, and GEUVADIS, respectively (**Fig. 6a**). The total recorded times for LMM-eGene and FastQTL were 423.0 and 864.0 h in OneK1K, 10.1 and 13.7 h in RatGTEx, and 5.0 and 13.4 h in GEUVADIS, respectively (**Fig. 6b**).

**Fig. 6:**
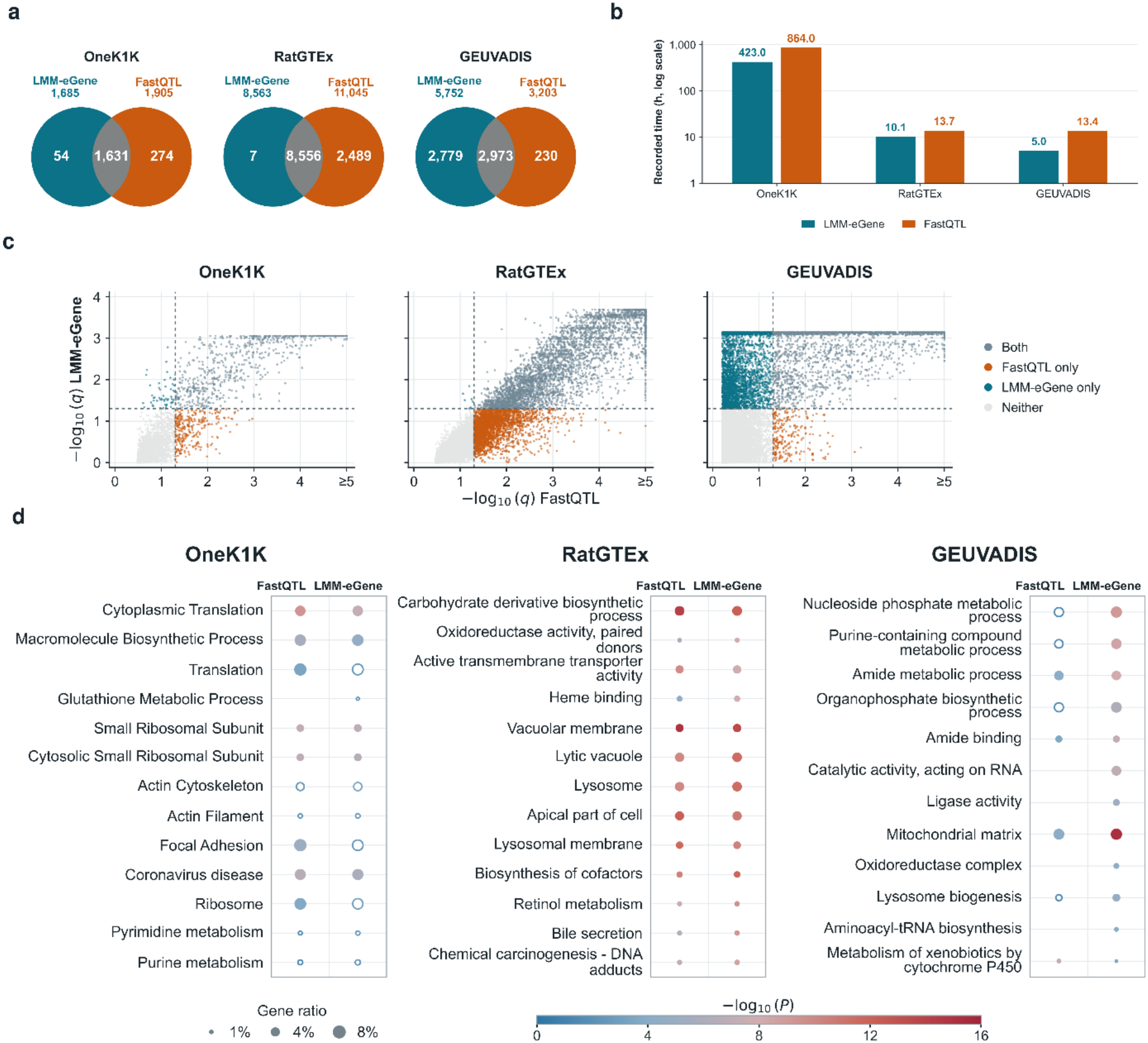
Comparison of eGene discovery, total recorded time, and functional enrichment between LMM-eGene and FastQTL. **a, eGene overlap**. Venn diagrams show the numbers of shared and method specific eGenes at each method’s estimated gene level *q* value ≤ 0.05. **b, Total recorded time**. Bars show the sums of recorded durations for the two methods, in hours on a logarithmic scale. **c, Gene level *q* values**. Each point represents a gene tested by both methods. The horizontal and vertical axes show −log_10_(*q*) for FastQTL and LMM-eGene, respectively. Dashed lines mark *q* = 0.05. Colors distinguish genes selected by both methods, FastQTL only, LMM-eGene only, or neither. **d, GO and KEGG enrichment**. Both methods used the same tested gene background within each dataset. Bubble area represents the proportion of the corresponding foreground gene set that overlaps each term, and color represents −log_10_(*P*) for nominal enrichment.

Gene rankings based on gene level *q* values were more concordant between the two methods in OneK1K and RatGTEx than in GEUVADIS (**Fig. 6c**). In OneK1K and RatGTEx, nearly all genes selected by LMM-eGene also passed the FastQTL threshold, whereas 274 and 2,489 genes, respectively, passed only the FastQTL threshold. GEUVADIS showed the opposite pattern: 2,779 genes passed only the LMM-eGene threshold, compared with 230 that passed only the FastQTL threshold. Accordingly, the upper left quadrant of the GEUVADIS scatterplot contained substantially more genes than the lower right quadrant.

The eGene sets yielded different functional enrichment results (**Fig. 6d**). In OneK1K, focal adhesion passed pathway level correction for FastQTL but not for LMM-eGene. In RatGTEx, heme binding passed correction for both methods, with a smaller *p* value for LMM-eGene. In GEUVADIS, catalytic activity acting on RNA passed correction for LMM-eGene but not for FastQTL. These results describe similarities and differences in the functional annotations of the two eGene sets.

### An interactive web application for LMM-eGene analysis

To facilitate the application of LMM-eGene, we developed an interactive web application that enables users to perform eGene identification and downstream functional enrichment analysis through a graphical interface without requiring programming expertise (**Fig. 7**). The application supports all three random effect structures implemented in LMM-eGene, including subject random intercepts, kinship effects and low rank random effects.

**Fig. 7:**
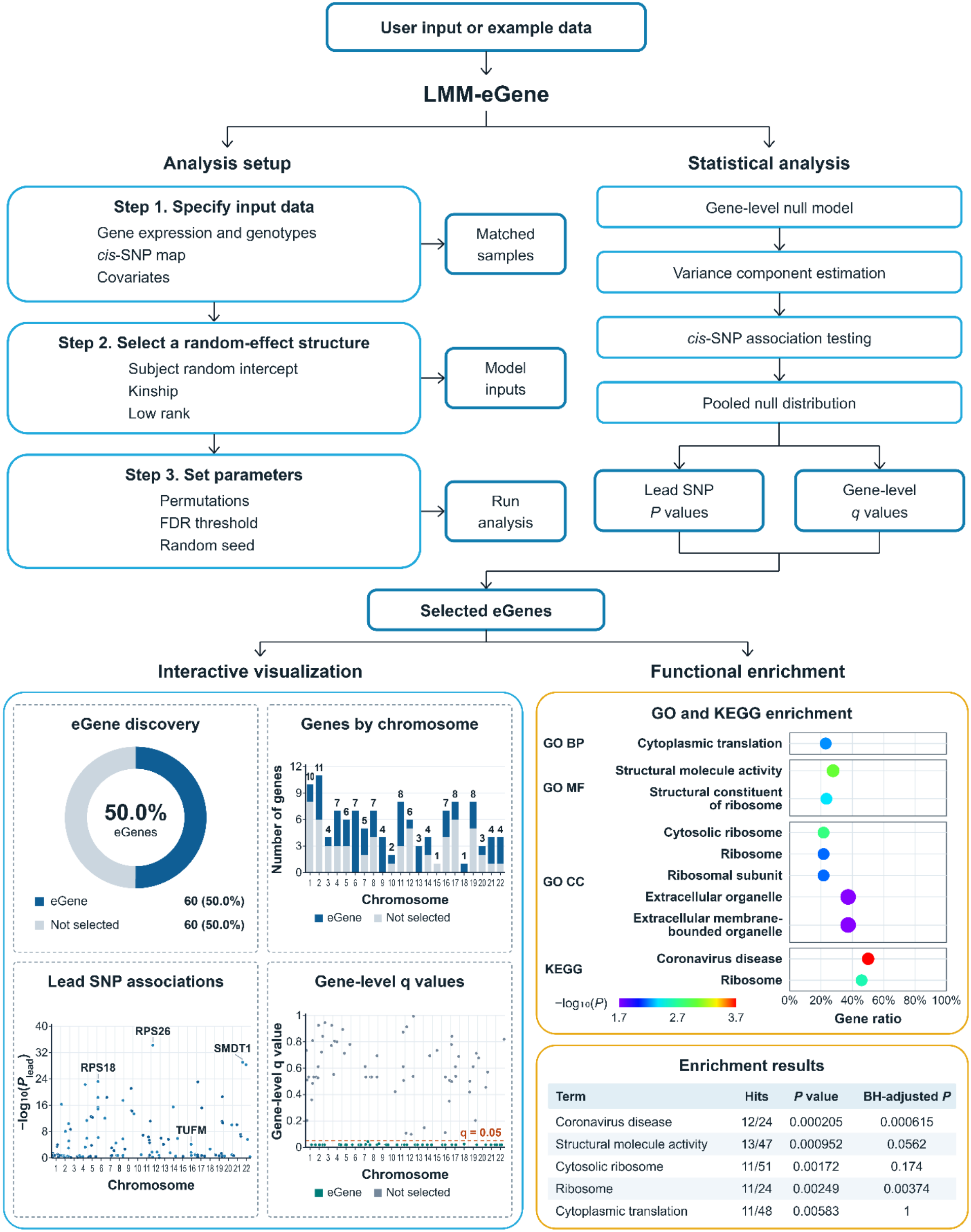
Overview of the LMM-eGene web application and analytical workflow. The web application integrates data input, model configuration, statistical analysis, interactive visualization and functional enrichment analysis. Users can upload their own datasets or select example datasets and specify one of three random effect structures: subject random intercepts, kinship effects or low rank random effects. Variance components are estimated under the gene level null model, followed by *cis*-SNP association testing and construction of a pooled permutation-based null distribution. eGenes are identified according to the specified gene level *q* value threshold. The lower left panel shows the proportion and chromosomal distribution of identified eGenes, −log_10_(*P*) and gene level *q* values. The dashed orange line indicates the gene level *q* value threshold of 0.05. The lower right panel displays functional enrichment results for GO biological processes (BP), molecular functions (MF), cellular components (CC) and KEGG pathways.

Users can upload their own datasets or load example datasets. The analytical workflow comprises three main steps: specifying the input data, selecting the appropriate random effect structure and configuring the analysis parameters. Input data include gene expression and genotype matrices, *cis*-SNP mappings, covariates and model-specific information. After specifying the number of permutations, the gene level *q* value threshold and the random seed, users can initiate the analysis by clicking ‘Run analysis’. The application automatically performs variance component estimation under the gene level null model, *cis*-SNP association testing and permutation-based estimation of gene level *q* values. Genes with *q* values at or below the specified threshold are identified as eGenes.

Upon completion, interactive visualizations display the proportion and chromosomal distribution of identified eGenes, the genomic distribution of lead *cis*-SNP association signals and gene level *q* values. The application further performs GO and KEGG enrichment analyses directly on the identified eGenes, using all tested genes as the input background. Users can interactively explore individual gene associations, filter significant eGenes and download association statistics, functional enrichment results and publication quality figures for downstream analyses.

## Discussion

In this study, we developed LMM-eGene, a unified linear mixed model framework for efficient eGene identification in the presence of structured dependencies among observations. Existing molecular QTL mapping methods have substantially improved the computational scalability of genetic association analyses^5,6,8,22^. However, the increasing availability of single cell expression data, genetically related populations and high dimensional molecular phenotypes presents challenges for accommodating diverse covariance structures within a common analytical framework. By formulating *cis*-SNP association testing in terms of covariance weighted partial correlations, LMM-eGene provides a unified statistical representation for subject random intercepts, kinship effects and low rank random effects while exploiting the computational properties of each covariance structure.

An important finding of our simulations was that LMM-eGene improved the detection of true eGenes at matched false positive counts across all three settings, with the most pronounced improvements observed for genes with moderate genetic effects. Strong genetic signals were generally detectable by both methods, whereas weak signals remained difficult to distinguish from background variation. Moderate genetic effects therefore provided greater scope for improvements in detection through covariance adjustment. These findings are consistent with the principle that accounting for correlations among observations can improve statistical efficiency and reduce the influence of structured background variation on association testing^10,11,15,18^.

The computational efficiency of LMM-eGene arises primarily from separating gene level covariance estimation from SNP-level association testing. Repeated estimation of variance components represents a substantial computational burden in genome wide mixed model analyses^18–21^. By estimating variance components once per gene under the null model and reusing the resulting covariance structure throughout the *cis* scan, LMM-eGene reduces association testing to batches of weighted inner products. Across all three random effect structures, computational efficiency is further improved by precomputing SNP independent quantities, caching reusable matrix products across genes and processing candidate *cis*-SNPs in batches. In addition, Subject level summary statistics reduce redundant computations across cells from the same donor, eigen decomposition enables efficient computation in the kinship eigenspace, and the Woodbury identity reduces operations involving low rank covariance structures to lower dimensional matrix computations. The observed computational gains were particularly pronounced in the subject random intercept and low rank settings. By contrast, computational costs in the kinship setting remained more sensitive to sample size owing to the dense structure of the genomic relationship matrix. Despite the additional computational demands of modelling random effects, LMM-eGene achieved shorter runtimes than FastQTL, which does not explicitly model random effects, in most simulation configurations.

Applications to OneK1K, RatGTEx and GEUVADIS demonstrated the applicability of LMM-eGene across distinct biological systems and dependence structures. Although LMM-eGene and FastQTL identified substantially overlapping eGene sets in OneK1K and RatGTEx, greater differences were observed in GEUVADIS. In particular, enrichment for catalytic activity acting on RNA was supported after multiple testing correction for the eGenes identified by LMM-eGene but not for those identified by FastQTL, whereas enrichment patterns involving translation and metabolic processes were broadly shared between methods across the datasets. These observations suggest that covariance adjustment and gene level significance estimation can influence the functional composition of identified eGene sets. However, as the underlying causal status of individual genes is unknown in real datasets, differences in discovery counts do not necessarily reflect differences in statistical power. The contrasting patterns of eGene discovery may partly reflect the distinct dependence structures underlying the three datasets. In OneK1K, donor level aggregation may not fully account for differences in expression precision arising from unequal cell numbers across donors. In RatGTEx, failure to explicitly model genetic relatedness may lead to underestimated standard errors and inflated association statistics.

Insufficient adjustment for these sources of variation could increase the risk of false positive discoveries. Conversely, in GEUVADIS, shared variation attributable to latent biological and technical factors may obscure genuine genetic associations. By capturing this variation through a low rank covariance structure, LMM-eGene may reduce residual variability and improve detection sensitivity. These findings highlight the potential importance of modelling dataset specific dependence structures for both false positive control and statistical power.

The web application provides a convenient platform for exploratory analyses, parameter evaluation and the analysis of small-scale datasets. Its browser-based implementation allows users to perform eGene identification without transferring expression and genotype data to a remote server. However, computational and memory requirements increase with the number of observations, genes and candidate *cis*-SNPs. For large-scale applications, particularly those involving extensive single cell datasets or dense genotype matrices, we recommend running the R implementation locally or on high-performance computing clusters to take advantage of greater memory capacity and parallel computing resources.

## Methods

### Linear mixed model and variance estimation

For each gene *j* and its *k*th *cis*-SNP, gene expression was modeled using a unified linear mixed model,

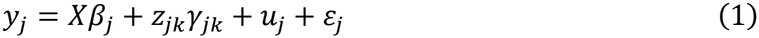

Here, *y*_*j*_ = (*y*_1*j*_, …, *y*_*nj*_)^*T*^ is the expression vector of gene *j* across all cells, *X* = (*X*_*ct*_) is the fixed effect covariate matrix, *β*_*j*_ contains its coefficients, *z*_*jk*_ is the cell level genotype vector of the *k*th *cis*-SNP, *γ*_*jk*_ is the SNP effect, 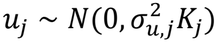 is the random effect, and 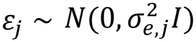 is the residual error. The marginal covariance of *y*_*j*_ was written as *Var* 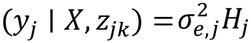, where 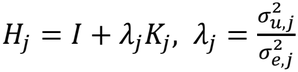. This formulation accommodates three random effect structures. For single cell data with subject level random intercepts, *H*_*j*_ = *I* + *λ*_*j*_*SS*^*T*^, where *S* is the cell to subject indicator matrix. For kinship based LMMs, *H*_*j*_ = *I* + *λ*_*j*_*K*, where *K* = *QDQ*^T^ is the kinship or genetic relationship matrix. For general low rank random effects, *H*_*j*_ = *I* + *λ*_*j*_ *UU*^*T*^, where *U* is a low rank random effect design matrix.

For each gene, the variance ratio *λ*_*j*_ was estimated once under the null model without *cis*-SNP effects and subsequently fixed throughout the association scan. For subject random intercepts, we used a residual analysis of variance (ANOVA) estimator based on within subject and between subject variation, accounting for unequal numbers of observations per subject. For kinship and low rank random effects, we used restricted Haseman–Elston regression (REHE) to estimate variance components from covariate adjusted residual cross products. Detailed derivations are provided in **Supplementary Sections 1.2**.

### Covariance adjusted *cis*-SNP scans

Given the fitted *H*_*j*_, we removed fixed effects using the covariance weighted projection matrix

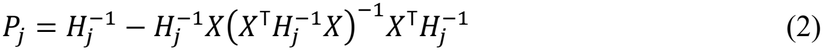

Using equation (2), we calculated the LMM-adjusted partial correlation for each SNP as

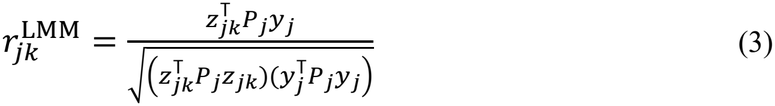

We evaluated the cross products in equation (3) in batches across the candidate *cis*-SNPs for each gene (**Supplementary Section 1.3**). The batch calculation evaluates a separate marginal association for each SNP; it does not fit all SNP effects in a single model. We used three structure-specific identities to avoid forming or explicitly inverting the full covariance matrix.

For subject random intercepts, let *C*_*i*_ be the observations belonging to subject *i* and *n*_*i*_ = |*C*_*i*_|. Because genotypes are shared within subjects, *z*_*jk*_ = *Sg*_*jk*_, where *g*_*jk*_ is the subject level genotype vector. For arbitrary observation level vectors *a* and *b*, the weighted inner product is

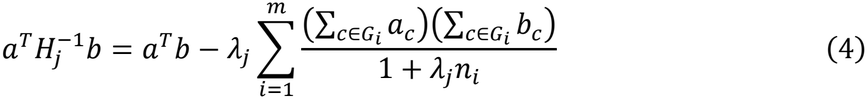

Here, *m* is the number of subjects. Equation (4) uses subject level sums to compute the covariance correction while retaining the cell level phenotype in the association model (**Supplementary Section 2.2**). For kinship effects, we used the eigen decomposition *K* = *QDQ*^T^, with eigenvalues *d*_1_, …, *d*_*n*_. The weighted inner products were evaluated in the kinship eigenspace as

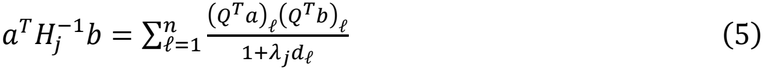

The same decomposition in equation (5) was reused for genes scanned with the same *K* (**Supplementary Section 2.3**). For low rank effects, the Woodbury identity gives

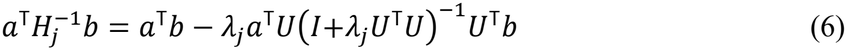

Equation (6) replaces a full covariance solve with a solve involving a matrix whose dimension is the number of columns of *U* (**Supplementary Section 2.4**).

To further reduce computational costs, we reused SNP independent quantities within each gene and cached compatible matrix products across genes. For each gene, we generally factorized the small matrix 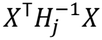 once and reused the resulting factors across all candidate *cis*-SNPs, avoiding explicit matrix inversion and repeated covariate fitting. Candidate *cis*-SNPs were processed in batches using matrix operations. Only the diagonal elements of 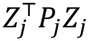 were required, avoiding construction of the full SNP-by-SNP matrix. Neither the projection matrix *P*_*j*_ nor the dense inverse covariance matrix 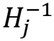 needed to be explicitly constructed or stored. These strategies reduced redundant computations and memory requirements without changing the association statistic (**Supplementary Section 2.5**).

### Nominal SNP level association

For SNP level reporting, we converted equation (3) to a *t* statistic with *ν* = *n* − *rank*(*X*) − 1 degrees of freedom:

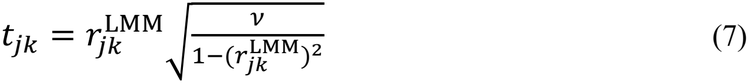

We calculated the nominal two-sided *P* value as *p*_*jk*_ = 2[1 − *F*_*ν*_(|*t*_*jk*_|)], where *F*_*ν*_ is the cumulative distribution function of Student’s *t* distribution. The reference distribution for equation (7) is approximate when the covariance is estimated. Nominal *P* values were used to report SNP-level associations, not to select eGenes.

### Gene level selection using a pooled permutation background

For each gene, we summarized the observed and permuted scans by their maximum absolute LMM-adjusted partial correlations across candidate *cis*-SNPs:

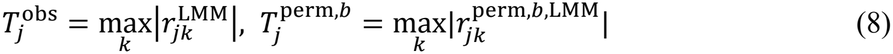

In equation (8), *b* = 1, …, *B* indexes genotype permutations. We permuted genotype rows jointly across the *cis*-SNPs of each gene, at the donor level for subject random intercepts and at the observation level for kinship and low rank models. Expression, fixed covariates, and the fitted covariance were held fixed. Joint row permutation retains the within window dependence among SNPs but does not establish exchangeability relative to the fixed covariates or covariance structure.

For a candidate threshold *v*, we counted observed genes and averaged the corresponding background counts over permutations:

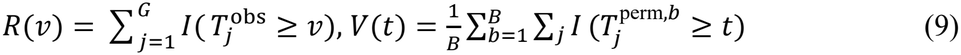

Here, *G* denotes the number of genes in the joint discovery analysis and *I*(·) is the indicator function. Using the pooled counts in equation (9), we estimated the gene-level false discovery rate as

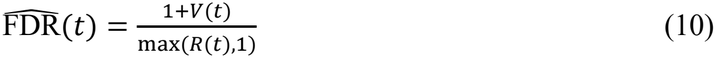

We evaluated equation (10) at the distinct observed values, denoted by *T*. The selection threshold was the smallest *v* ∈ *T* with 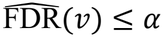; if no threshold qualified, no genes were selected. Equivalently, we assigned each gene the *q* value

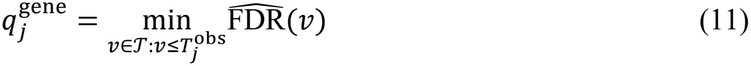

Genes satisfying 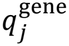 ≤ *α* in equation (11) were selected as eGenes. In the real data applications, we used *B* = 20 and *α* = 0.05.

To assess the sensitivity of eGene identification to the number of permutations, we compared analyses using 1–500 permutations with a reference analysis using 1,000 permutations.

Agreement was quantified using the Jaccard index for selected eGene sets and Spearman’s rank correlation for gene level *q* values. We used 20 permutations for subsequent LMM-eGene analyses, based on the high concordance observed across most simulation configurations (**Supplementary Fig. 1**).

### Simulation methods

We conducted two complementary simulation studies. The first evaluated the statistical calibration, detection power and computational performance of LMM-eGene under three random effect structures. Starting from a baseline of 500 subjects, 1,000 genes and 1,000 candidate *cis*-SNPs per gene, we independently varied each dimension to obtain seven configurations per structure. All-null datasets were used to assess SNP level type I error rates and genomic control factors, whereas datasets containing 10% causal genes on average were used to evaluate power and empirical FDR. Detailed simulation procedures and results are provided in **Supplementary Section 4 and Supplementary Figs. 1–4**.

We also simulated 18 configurations comprising three random effect structures and six sample sizes per structure. The second simulation study compared LMM-eGene with FastQTL. Each dataset contained 6,000 genes, of which 600 (10%) were randomly designated as true eGenes and equally divided into weak, moderate and strong genetic effect groups. The subject random intercept setting comprised 10,000–60,000 cells from 500 donors, whereas the kinship and low rank settings comprised 400–900 and 1,000–6,000 individuals, respectively.

Genotypes were simulated using msprime (v.1.3.4)^33^ across 22 independent chromosomal segments, with recombination and mutation rates of 1.0 × 10^−8^ and 1.2 × 10^−8^ per base pair per generation, respectively. Biallelic SNPs with a minor allele frequency ≥ 0.05 and a minor allele count ≥ 10 were retained. Candidate *cis*-SNPs were restricted to within ±1 Mb of each gene’s transcription start site, yielding approximately 1,000 SNPs per gene in the subject random-intercept and low rank settings and 3,500 in the kinship setting.

Background random effect variances were set to 0.08, 0.45 and 0.60 for the subject random intercept, kinship and low rank settings, respectively. The corresponding weak, moderate and strong *cis*-genetic variances were (0.003, 0.008, 0.025), (0.018, 0.040, 0.075) and (0.0008, 0.0025, 0.0100), respectively. In the subject random intercept setting, donors contributed unequal numbers of cells, with cells from the same donor sharing genotypes and gene specific random intercepts *K* = *SS*^*T*^. In the kinship setting, approximately one-third of individuals belonged to simulated three generation pedigrees, with offspring genotypes generated through Mendelian transmission and recombination. The genomic relationship matrix was constructed from 50,000 independently simulated background SNPs. In the low rank setting, *K* = *UU*^*T*^, where *U* comprised 50 standardized Gaussian latent factors.

### Real data applications

The OneK1K subset comprised 463,496 CD4 naïve and central memory T cells from 980 donors^26^. To account for dependence among cells from the same donor, we used the model

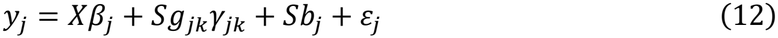

Here, *S* maps cells to donors, *g*_*jk*_ is the donor level genotype vector, and *b*_*j*_ contains the donor random intercepts, with covariance 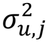 *I*. The random effect covariance kernel is *SS*^*T*^. Fixed effects included an intercept, age, sex, six genotype principal components, log library size, log number of detected genes, and pool indicators. Candidate SNPs were restricted to within ±1 Mb of the gene coordinates used in the original OneK1K QTL analysis. The RatGTEx liver dataset comprised liver expression profiles from 411 male heterogeneous stock rats^27^. To account for genetic relatedness among individuals, we used the model

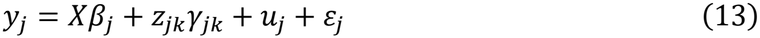

With 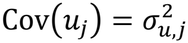 *K*, Here *K* is the kinship matrix used for the association scan. Fixed effects included an intercept, five genotype principal components, and 20 expression principal components. Candidate SNPs were restricted to within ±1 Mb of each gene’s transcription start site. The GEUVADIS subset comprised lymphoblastoid cell line expression profiles from 421 donors^28^. Technical replicate counts were summed within each donor before normalization. We used the low rank model

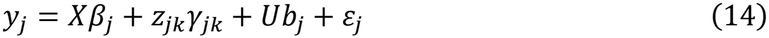

Here, *U* is a rank=20 design matrix derived from expression data after accounting for fixed covariates. With 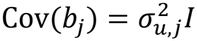, the random effect covariance kernel is *UU*^*T*^. Fixed effects included an intercept, sex, population, and the number of technical replicates per donor. Candidate SNPs were restricted to within ±1 Mb of the gene coordinates supplied in the GEUVADIS expression files.

All three models used residual covariance 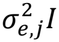. For each dataset, we constructed a pooled background from 20 genotype permutations per gene and selected eGenes at an estimated gene-level *q* value ≤ 0.05. We then examined the genomic distribution of lead *cis* associations and performed functional enrichment analysis of the selected eGenes.

### Reporting summary

Further information on research design is available in the Nature Portfolio Reporting Summary linked to this article.

## Data availability

The processed single cell data, matched genotypes and covariates from the OneK1K cohort are publicly available through Zenodo (https://doi.org/10.5281/zenodo.18910121). Liver gene expression data, genotypes and sample metadata from heterogeneous stock rats were obtained from the RatGTEx database (version 4; https://ratgtex.org/download/). The corresponding raw RNA sequencing data are available through the Gene Expression Omnibus (GEO) under accession number GSE200453. Gene expression data, genotypes and sample metadata from the GEUVADIS project are available through ArrayExpress under accession number E-GEUV-1. The simulated datasets can be regenerated using the simulation scripts, parameter settings and random seeds provided with the source code.

## Code availability

The source code for LMM-eGene, together with example datasets, implementation details and scripts for reproducing the simulations, real data analyses and figures, is publicly available on GitHub (https://github.com/jzou043-sketch/LMM-eGene/tree/main/reproducibility). The version used in this study is archived on Zenodo (https://doi.org/10.5281/zenodo.25569455). A freely accessible interactive web application is available at https://jzou043-sketch.github.io/LMM-eGene/.

## Acknowledgments

We thank the OneK1K, RatGTEx and GEUVADIS research teams for generating and making their datasets publicly available. We also acknowledge the developers of the open-source software and computational tools used in this study. This research received no specific funding.

## Author contributions

J.Z., Z.J. and S.X. conceived and designed the study. J.Z. developed the statistical methodology, designed and developed the interactive web application, performed the simulation studies and real data analyses, and prepared the figures. C.M. and T.X. contributed to data processing, statistical analyses and interpretation of the results. X.L., Z.J. and S.X. contributed to methodological development, interpreted the results and supervised the research. J.Z. drafted the manuscript. All authors reviewed, revised and approved the final manuscript.

## Additional information

Supplementary information Supplementary material is available with this article.

