## Supplementary Information for "LMM-eGene: A unified and efficient linear mixed model framework for eGene identification"

Junlin Zouᵃ, Chuanxin Moᵇ, Tianfu Xuᵇ, Xiaolei Liuᶜ*, Zhenyu Jiaᵃ* and Shizhong Xuᵃ*

ᵃ Department of Botany and Plant Sciences, University of California, Riverside, CA 92521, USA

ᵇ School of Life Science and Agriculture & Forestry, Southwest University of Science and Technology, Mianyang 621010, China

ᶜ College of Animal Science and Technology, Huazhong Agricultural University, Wuhan 430070, China

*Corresponding authors: Xiaolei Liu ([xiaoleiliu@mail.hzau.edu.cn](mailto:xiaoleiliu@mail.hzau.edu.cn)), Zhenyu Jia ([zhenyuj@ucr.edu](mailto:zhenyuj@ucr.edu)) and Shizhong Xu ([shxu@ucr.edu](mailto:shxu@ucr.edu)).

**1 A unified and efficient linear mixed model framework for eGene identification**

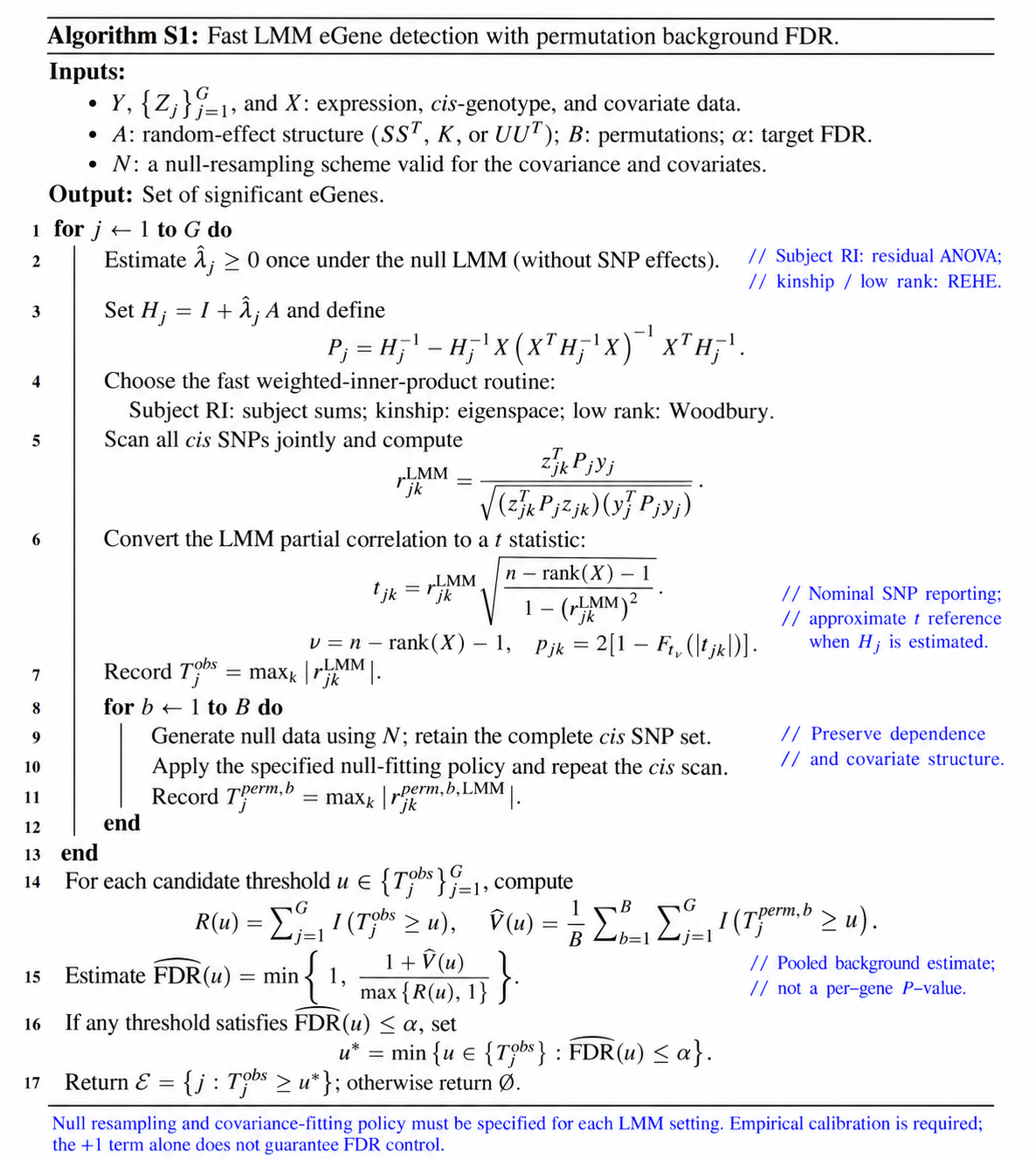

**1.1 Model formulation and three random effect structures**

For each gene $j$ and its $k$th *cis*-SNP, we consider the linear mixed model

$$y_{j}=X\beta_{j}+z_{jk}\gamma_{jk}+u_{j}+\varepsilon_{j}$$

where $y_{j}$ is the gene expression vector across $n$ observations, $X$ is the fixed effect covariate matrix, and $\beta_{j}$ contains its coefficients. The vector $z_{jk}$ represents SNP genotypes, and $\gamma_{jk}$ is the SNP effect. The random effect $u_{j}$ accounts for correlations among observations, while $\varepsilon_{j}$ represents residual error. We assume $u_{j}\sim N(0,\sigma_{u,j}^{2}K_{j}),\varepsilon_{j}\sim N(0,\sigma_{e,j}^{2}I)$ with the two components independent. Thus, $Var(y_{j}\mid X,z_{jk})=\sigma_{e,j}^{2}H_{j},H_{j}=I+\lambda_{j}K_{j},\lambda_{j}=\frac{\sigma_{u,j}^{2}}{\sigma_{e,j}^{2}}$.

We consider three random effect structures. Subject random intercepts: For single cell data, multiple cells from the same subject share a random intercept^1,2^. Let $S$ be the cell-to-subject indicator matrix. We specify $u_{j}=Sb_{j},b_{j}\sim N(0,\sigma_{u,j}^{2}I),H_{j}=I+\lambda_{j}SS^{\top}$. Because cells from the same subject share their genotype, the cell level genotype vector is $z_{jk}=Sg_{jk}$, where $g_{jk}$ contains subject level genotypes. Kinship random effects: For related individuals, let $K$ denote the kinship or genetic relationship matrix. We perform the eigendecomposition $K=QDQ^{T}$, where $Q$ is an orthogonal matrix, whose columns are the eigenvectors of $K$, and $D$ is a diagonal matrix containing the corresponding eigenvalues. We specify $u_{j}\sim N(0,\sigma_{u,j}^{2}K)$, yielding $H_{j}=I+\lambda_{j}K=Q(I+\lambda_{j}D)Q^{T}$. This structure accounts for correlations in gene expression arising from genetic relatedness among individuals^3,4^. Low rank random effects: For dependence represented by a low rank design matrix $U$, we specify $u_{j}=Ub_{j},b_{j}\sim N(0,\sigma_{u,j}^{2}I),H_{j}=I+\lambda_{j}UU^{\top}$. The columns of $U$ represent the specified random effect factors^5,6^. These three settings share the same model formulation. Their difference lies in the covariance structure: $K_{j}=SS^{\top}$, $QDQ^{T}$, or $UU^{\top}$, respectively.

**1.2 Null model variance component estimation**

For each gene $j$, variance components are estimated under the null model without a *cis*-SNP effect, $y_{j}=X\beta_{j}+u_{j}+\varepsilon_{j}$. The corresponding covariance is $Var(y_{j}\mid X)=\sigma_{u,j}^{2}K_{j}+\sigma_{e,j}^{2}I,$

$\lambda_{j}=\frac{\sigma_{u,j}^{2}}{\sigma_{e,j}^{2}}$. The estimated ratio $\hat{\lambda}_{j}$ is then fixed for all *cis*-SNP tests of gene $j$, avoiding repeated variance component estimation for each SNP–gene pair^4,7^.

Subject random intercepts: For $K_{j}=SS^{\top}$, the implementation uses residual ANOVA approximation. We first regress $y_{j}$ on $X$ and obtain $e_{j}=M_{X}y_{j},M_{X}=I-X(X^{\top}X)^{-1}X^{\top}$. Let $C_{i}$ denote the observations from subject $i$, $n_{i}=\mid C_{i}\mid$, and $m$ the number of subjects. The mean residual within subject $i$ is $\bar{e}_{ij}=\frac{1}{n_{i}}\sum_{c\in C_{i}} e_{cj}$. The within subject and between subject sums of squares are calculated as

$$SSW_{j}=\sum_{i=1}^{m} \sum_{c\in C_{i}} (e_{cj}-\bar{e}_{ij})^{2}$$

$$SSB_{j}=max\{0,\sum_{c=1}^{n} e_{cj}^{2}-SSW_{j}\}$$

Their mean squares are

$$MSW_{j}=\frac{SSW_{j}}{n-m},MSB_{j}=\frac{SSB_{j}}{m-1}$$

To accommodate unequal observation numbers across subjects, define

$$n_{0}=\frac{n-\sum_{i=1}^{m} n_{i}^{2}/n}{m-1}$$

The variance estimates are $\hat{\sigma}_{e,j}^{2}=MSW_{j},\hat{\sigma}_{u,j}^{2}=max\{0,\frac{MSB_{j}-MSW_{j}}{n_{0}}\}$ and $\hat{\lambda}_{j}=\frac{\hat{\sigma}_{u,j}^{2}}{\hat{\sigma}_{e,j}^{2}}$. This calculation follows the classical ANOVA estimator for an intercept only random intercept model. The implementation returns $\hat{\lambda}_{j}=0$ when the mean square degrees of freedom are nonpositive or the variance estimates do not permit a valid ratio.

Kinship and low rank random effects**:** For $K_{j}=QDQ^{T}$ or $K_{j}=UU^{T}$, we estimate variance components using restricted Haseman–Elston regression (REHE)^8^. Under the null model,

$$y_{j}=X\beta_{j}+u_{j}+\varepsilon_{j}$$

$$u_{j}\sim N(0,\sigma_{u,j}^{2}K_{j}),\varepsilon_{j}\sim N(0,\sigma_{e,j}^{2}I)$$

We first remove the fixed effects by ordinary least squares,

$$\hat{\beta}_{j}=(X^{T}X)^{-1}X^{T}y_{j}$$

$$e_{j}=y_{j}-X\hat{\beta}_{j}=M_{X}y_{j}$$

The expected residual cross product matrix is

$$E(e_{j}e_{j}^{T})=\sigma_{e,j}^{2}M_{X}+\sigma_{u,j}^{2}M_{X}K_{j}M_{X}$$

For each pair of observations $a$ and $b$, we have

$$E(e_{aj}e_{bj})=\sigma_{e,j}^{2}(M_{X})_{ab}+\sigma_{u,j}^{2}(M_{X}K_{j}M_{X})_{ab}$$

Let $K_{j}^{*}=M_{X}K_{j}M_{X}$. Stacking the residual cross products across all observation pairs yields the following regression model:

$$\left[ \begin{matrix} e_{1j}e_{1j} \\ e_{1j}e_{2j} \\ \vdots\\ e_{nj}e_{nj} \end{matrix} \right]=\left[ \begin{matrix} (M_{X}\left. ) \right._{11} & (K_{j}^{*}\left. ) \right._{11} \\ (M_{X}\left. ) \right._{12} & (K_{j}^{*}\left. ) \right._{12} \\ \vdots& \vdots\\ (M_{X}\left. ) \right._{nn} & (K_{j}^{*}\left. ) \right._{nn} \end{matrix} \right]\left[ \begin{matrix} \sigma_{e,j}^{2} \\ \sigma_{u,j}^{2} \end{matrix} \right]+\eta_{j}$$

where $\eta_{j}$ denotes the regression error vector. The variance components are estimated by solving the following nonnegative least squares problem:

$$\min_{\sigma_{e,j}^{2}\geq0,\sigma_{u,j}^{2}\geq0} \overset{n}{\underset{a=1}{\sum}} \overset{n}{\underset{b=1}{\sum}} \left[ e_{aj}e_{bj}-\sigma_{e,j}^{2}\left( M_{X} \right)_{ab}-\sigma_{u,j}^{2}\left( K_{j}^{*} \right)_{ab} \right]^{2}$$

The estimated variance component ratio is then calculated as $\hat{\lambda}_{j}=\hat{\sigma}_{u,j}^{2}/\hat{\sigma}_{e,j}^{2}$. For all three structures, the resulting $\hat{\lambda}_{j}$ defines $\hat{H}_{j}=I+\hat{\lambda}_{j}K_{j},$ which is reused throughout the *cis*-SNP scan.

**1.3 Derivation of the LMM adjusted partial correlation**

For gene $j$ and *cis*-SNP $k$, consider the model

$$y_{j}=X\beta_{j}+z_{jk}\gamma_{jk}+u_{j}+\varepsilon_{j}$$

with marginal covariance $\sigma_{e,j}^{2}H_{j}$. After null model estimation, $H_{j}=I+\hat{\lambda}_{j}K_{j}$ is held fixed throughout the *cis*-SNP scan. We derive the association statistic by whitening the observations and removing the fixed effect covariates.

**1.3.1 Whitening the model**

Let $H_{j}^{-1/2}$ denote the symmetric inverse square root of $H_{j}$, and define $y_{j}^{*}=H_{j}^{-1/2}y_{j},X_{j}^{*}=H_{j}^{-1/2}X,z_{jk}^{*}=H_{j}^{-1/2}z_{jk}$. The transformed model is

$$y_{j}^{*}=X_{j}^{*}\beta_{j}+z_{jk}^{*}\gamma_{jk}+\eta_{j}^{*}$$

Where $\eta_{j}^{*}=H_{j}^{-1/2}(u_{j}+\varepsilon_{j})$. For the specified covariance, $Var(\eta_{j}^{*})=H_{j}^{-1/2}(\sigma_{e,j}^{2}H_{j})H_{j}^{-1/2}=\sigma_{e,j}^{2}I$. Thus, whitening converts the correlated error model into a regression model with spherical error covariance. When $H_{j}$ is estimated, this transformation uses the fitted covariance as a working covariance.

**1.3.2 Removing fixed effects**

The residual projection matrix in the whitened space is $M_{j}^{*}=I-X_{j}^{*}(X_{j}^{*\top}X_{j}^{*})^{-1}X_{j}^{*\top}$. The covariate adjusted phenotype and genotype vectors are $e_{y,j}^{*}=M_{j}^{*}y_{j}^{*},e_{z,jk}^{*}=M_{j}^{*}z_{jk}^{*}$. Their standardized residual inner product defines the LMM-adjusted partial correlation:

$$r_{jk}^{\mathrm{LMM}}=\frac{e_{z,jk}^{*\top}e_{y,j}^{*}}{\sqrt{e_{z,jk}^{*\top}e_{z,jk}^{*}}\sqrt{e_{y,j}^{*\top}e_{y,j}^{*}}}$$

Because $M_{j}^{*}$ is symmetric and idempotent, $M_{j}^{*\top}=M_{j}^{*},(M_{j}^{*})^{2}=M_{j}^{*}$. The numerator simplifies to $e_{z,jk}^{*\top}e_{y,j}^{*}=z_{jk}^{*\top}M_{j}^{*}y_{j}^{*}$ and the two denominator terms simplify similarly. Expressing the statistic in the original coordinates. Define $P_{j}=H_{j}^{-1/2}M_{j}^{*}H_{j}^{-1/2}$. Substituting $X_{j}^{*}=H_{j}^{-1/2}X$ gives $P_{j}=H_{j}^{-1}-H_{j}^{-1}X(X^{\top}H_{j}^{-1}X)^{-1}X^{\top}H_{j}^{-1}$. Consequently, $e_{z,jk}^{*\top}e_{y,j}^{*}=z_{jk}^{\top}P_{j}y_{j}$, $e_{z,jk}^{*\top}e_{z,jk}^{*}=z_{jk}^{\top}P_{j}z_{jk}$, and

$e_{y,j}^{*\top}e_{y,j}^{*}=y_{j}^{\top}P_{j}y_{j}$. The final statistics are therefore

$$r_{jk}^{\mathrm{LMM}}=\frac{z_{jk}^{\top}P_{j}y_{j}}{\sqrt{z_{jk}^{\top}P_{j}z_{jk}}\sqrt{y_{j}^{\top}P_{j}y_{j}}}$$

This statistic measures the remaining linear association between genotype and expression after adjusting for fixed effects and the specified random effect covariance. Its value lies between $-1$ and $1$, provided both residual quadratic forms are positive. A positive value indicates a positive covariate adjusted association, whereas a negative value indicates a negative association.

**1.4 SNP level hypothesis testing**

For each gene $j$ and *cis*-SNP $k$, we test

$$H_{0}:\gamma_{jk}=0,H_{1}:\gamma_{jk}\neq0$$

The variance ratio $\hat{\lambda}_{j}$ is estimated under the null model and fixed for all *cis*-SNP tests of gene $j$. Using the LMM adjusted partial correlation from Section 1.3, the test statistic is

$$t_{jk}=r_{jk}^{\mathrm{LMM}}\sqrt{\frac{n-rank(X)-1}{1-(r_{jk}^{\mathrm{LMM}})^{2}}}$$

The corresponding two sided nominal $P$ value is

$$p_{jk}=2[1-F_{t_{\nu}}(\mid t_{jk}\mid)],\nu=n-rank(X)-1$$

This conversion allows SNP level testing without refitting the mixed model for each variant. Because the covariance parameters are estimated from the data, the student $t$ reference distribution is used as an approximation, with calibration assessed through simulations.

Nominal SNP level $P$ values describe individual associations. Gene level significance and eGene selection are evaluated separately using the procedures in Section 3.

**2 Efficient algorithms for LMM association scanning**

**2.1 Computation without explicit projection matrices**

The LMM adjusted partial correlation requires three quantities: $z_{jk}^{\top}P_{j}y_{j},z_{jk}^{\top}P_{j}z_{jk},y_{j}^{\top}P_{j}y_{j}$

Where $P_{j}=H_{j}^{-1}-H_{j}^{-1}X(X^{\top}H_{j}^{-1}X)^{-1}X^{\top}H_{j}^{-1}$. Rather than constructing the $n\times n$ matrix $P_{j}$, we evaluate these quantities through weighted inner products and small linear system solves.

For each gene $j$, first calculate $X^{\top}H_{j}^{-1}X$ and $X^{\top}H_{j}^{-1}y_{j}$, and solve $(X^{\top}H_{j}^{-1}X)\hat{\beta}_{0,j}=X^{\top}H_{j}^{-1}y_{j}$. The phenotype residual quadratic form is then $y_{j}^{\top}P_{j}y_{j}=y_{j}^{\top}H_{j}^{-1}y_{j}-(X^{\top}H_{j}^{-1}y_{j})^{\top}\hat{\beta}_{0,j}$. These calculations are performed once per gene and reused across its *cis*-SNPs. For SNP $k$, the adjusted genotype–expression inner product is $z_{jk}^{\top}P_{j}y_{j}=z_{jk}^{\top}H_{j}^{-1}y_{j}-z_{jk}^{\top}H_{j}^{-1}X\hat{\beta}_{0,j}$. To obtain the adjusted genotype quadratic form, solve $(X^{\top}H_{j}^{-1}X)v_{jk}=X^{\top}H_{j}^{-1}z_{jk}$ and calculating $z_{jk}^{\top}P_{j}z_{jk}=z_{jk}^{\top}H_{j}^{-1}z_{jk}-z_{jk}^{\top}H_{j}^{-1}Xv_{jk}$. Finally,

$$r_{jk}^{\mathrm{LMM}}=\frac{z_{jk}^{\top}P_{j}y_{j}}{\sqrt{z_{jk}^{\top}P_{j}z_{jk}}\sqrt{y_{j}^{\top}P_{j}y_{j}}}$$

The factorization of the small matrix $X^{\top}H_{j}^{-1}X$ is reused for all SNPs, avoiding explicit matrix inversion and repeated covariate fitting. The required $H_{j}^{-1}$-weighted inner products are evaluated using subject-level summaries, kinship eigen decomposition, or low rank Woodbury computation. Thus, neither $P_{j}$ nor a dense $H_{j}^{-1}$ needs to be stored.

**2.2 Subject level summary statistics**

For the subject random intercept model$H_{j}=I+\lambda_{j}SS^{\top},$ where $S$ is the cell-to-subject indicator matrix and $\lambda_{j}$ denotes the estimated variance ratio held fixed during scanning. Let $C_{i}$ denote the cells belonging to subject $i$, $n_{i}=\mid C_{i}\mid$, and $m$ the number of subjects.

**2.2.1 Derivation of the weighted inner product**

Applying the Woodbury identity gives $H_{j}^{-1}=I-\lambda_{j}S(I+\lambda_{j}S^{\top}S)^{-1}S^{\top}$. Because each cell belongs to exactly one subject, $S^{\top}S=diag(n_{1},\ldots,n_{m})$ and therefore

$$(I+\lambda_{j}S^{\top}S)^{-1}=diag(\frac{1}{1+\lambda_{j}n_{1}},\ldots,\frac{1}{1+\lambda_{j}n_{m}})$$

For any two cell-level vectors $a,b\in\mathbb{R}^{n}$, $a^{\top}H_{j}^{-1}b=a^{\top}b-\lambda_{j}(S^{\top}a)^{\top}(I+\lambda_{j}S^{\top}S)^{-1}(S^{\top}b)$. The entries of $S^{\top}a$ and $S^{\top}b$ are within subject sums: $(S^{\top}a)_{i}=\sum_{c\in C_{i}} a_{c},(S^{\top}b)_{i}=\sum_{c\in C_{i}} b_{c}$. Since the sets $C_{i}$ partition all cells, $a^{\top}b=\sum_{i=1}^{m} \sum_{c\in C_{i}} a_{c}b_{c}$. Substituting these expressions yields

$$a^{\top}H_{j}^{-1}b=\overset{m}{\underset{i=1}{\sum}} \left[ \underset{c\in C_{i}}{\sum} a_{c}b_{c}-\frac{\lambda_{j}\left( \underset{c\in C_{i}}{\sum} a_{c} \right)\left( \underset{c\in C_{i}}{\sum} b_{c} \right)}{1+\lambda_{j}n_{i}} \right]$$

Thus, the weighted inner products required for association testing can be evaluated through subject level sums and cross products.

**2.2.2 Phenotype and covariate summaries**

Applying the general formula to the expression vector gives

$$y_{j}^{\top}H_{j}^{-1}y_{j}=\overset{m}{\underset{i=1}{\sum}} \left[ \underset{c\in C_{i}}{\sum} y_{cj}^{2}-\frac{\lambda_{j}\left( \underset{c\in C_{i}}{\sum} y_{cj} \right)^{2}}{1+\lambda_{j}n_{i}} \right]$$

For covariate $t$,

$$\left( X^{\top}H_{j}^{-1}y_{j} \right)_{t}=\overset{m}{\underset{i=1}{\sum}} \left[ \underset{c\in C_{i}}{\sum} X_{ct}y_{cj}-\frac{\lambda_{j}\left( \underset{c\in C_{i}}{\sum} X_{ct} \right)\left( \underset{c\in C_{i}}{\sum} y_{cj} \right)}{1+\lambda_{j}n_{i}} \right]$$

Similarly, for covariates $t_{1}$ and $t_{2}$,

$$\left( X^{\top}H_{j}^{-1}X \right)_{t_{1}t_{2}}=\overset{m}{\underset{i=1}{\sum}} \left[ \underset{c\in C_{i}}{\sum} X_{ct_{1}}X_{ct_{2}}-\frac{\lambda_{j}\left( \underset{c\in C_{i}}{\sum} X_{ct_{1}} \right)\left( \underset{c\in C_{i}}{\sum} X_{ct_{2}} \right)}{1+\lambda_{j}n_{i}} \right]$$

These quantities do not depend on the tested SNP and are computed once per gene scan.

**2.2.3 Genotype related summaries**

Let $g_{ijk}$ denote the genotype of subject $i$ for *cis*-SNP $k$ of gene $j$. All cells from the same subject share this genotype, so $z_{jk}=Sg_{jk},z_{cjk}=g_{ijk}\text{for }c\in C_{i}$. Consequently, $\sum_{c\in C_{i}} z_{cjk}=n_{i}g_{ijk}, \sum_{c\in C_{i}} z_{cjk}y_{cj}=g_{ijk}\sum_{c\in C_{i}} y_{cj}$. Substituting into the general weighted inner product formula gives

$$\begin{aligned} z_{jk}^{T}H_{j}^{-1}y_{j}&=\sum_{i=1}^{m} g_{ijk}\left( \sum_{c\in C_{i}} y_{cj} \right)\left( 1-\frac{\lambda_{j}n_{i}}{1+\lambda_{j}n_{i}} \right) \\ &=\sum_{i=1}^{m} \frac{g_{ijk}\sum_{c\in C_{i}} y_{cj}}{1+\lambda_{j}n_{i}} \end{aligned}$$

Using the same simplification,

$$(z_{jk}^{\top}H_{j}^{-1}X)_{t}=\sum_{i=1}^{m} \frac{g_{ijk}\sum_{c\in C_{i}} X_{ct}}{1+\lambda_{j}n_{i}}$$

and

$$\begin{matrix} z_{jk}^{T}H_{j}^{-1}z_{jk}=\overset{m}{\underset{i=1}{\sum}} \left[ n_{i}g_{ijk}^{2}-\frac{\lambda_{j}n_{i}^{2}g_{ijk}^{2}}{1+\lambda_{j}n_{i}} \right] \\ =\overset{m}{\underset{i=1}{\sum}} \frac{n_{i}g_{ijk}^{2}}{1+\lambda_{j}n_{i}} \end{matrix}$$

These expressions allow SNP-dependent calculations to use subject level genotypes directly.

**2.2.4 Cross product reuse and implementation**

The subject random intercept calculation separates quantities shared across genes from those specific to a gene or SNP–gene pair. Subject counts and covariate summaries can be computed once when the observation set, subject membership, and covariates remain unchanged. Expression related summaries are calculated separately for each gene. The dimensions and scope of reuse of the summary statistics and weighted cross products are summarized in **Supplementary Table 1**.

The implementation accumulates the required subject level summaries using Rcpp and evaluates the genotype related quantities for all *cis*-SNPs through matrix cross products. This avoids expanding subject level genotypes into a cell level genotype matrix. Although unweighted summaries can be reused across compatible genes, the weights $1/(1+\lambda_{j}n_{i})$ depend on the gene specific variance ratio. Therefore, weighted quantities generally need to be recalculated for each gene. The current scanner recomputes summaries within each call; cross gene caching provides an additional opportunity for acceleration.

By exploiting the shared genotype structure of cells from the same subject, the proposed algorithm reduces the computational complexity of each SNP dependent weighted inner product from $O(n)$ to $O(m)$ after a single aggregation step, where $n$ and $m$ denote the numbers of cells and subjects, respectively. The resulting summary statistics retain the within subject variation and cell level covariate information required for association testing. For a fixed variance component ratio, this algebraic reduction yields the same LMM adjusted partial correlation as the full cell level calculation, without explicitly constructing the covariance or projection matrices.

**2.3 Eigen decomposition for kinship models**

For the kinship model, $H_{j}=I+\lambda_{j}K,$ where $K\in\mathbb{R}^{n\times n}$ is the kinship or genetic relationship matrix and $\lambda_{j}$ denotes the estimated variance ratio held fixed during scanning. We evaluate the required weighted inner products in the eigenspace of $K$^9,10^.

**2.3.1 Eigen decomposition of the covariance matrix**

Because $K$ is symmetric and positive semidefinite, it can be decomposed as

$$K=QDQ^{\top},D=\mathrm{diag}(d_{1},\ldots,d_{n})$$

where $Q^{\top}Q=QQ^{\top}=I$ and $d_{\mathcal{l}}\geq0$. Consequently,

$$H_{j}=Q(I+\lambda_{j}D)Q^{\top}$$

and

$$H_{j}^{-1}=Q(I+\lambda_{j}D)^{-1}Q^{\top}$$

The matrix in the middle is diagonal:

$$(I+\lambda_{j}D)^{-1}=\mathrm{diag}(\frac{1}{1+\lambda_{j}d_{1}},\ldots,\frac{1}{1+\lambda_{j}d_{n}})$$

Thus, changing $\lambda_{j}$ changes only the diagonal weights; the eigenvectors and eigenvalues can be reused across genes sharing the same $K$.

**2.3.2 Derivation of the weighted inner product**

For any two observation level vectors $a,b\in\mathbb{R}^{n}$, define their rotated forms as

$$a^{*}=Q^{\top}a,b^{*}=Q^{\top}b$$

Then

$$\begin{aligned} a^{T}H_{j}^{-1}b&=a^{T}Q\left( I+\lambda_{j}D \right)^{-1}Q^{T}b \\ &=a^{*T}\left( I+\lambda_{j}D \right)^{-1}b^{*} \end{aligned}$$

Because the inverse diagonal matrix acts separately on each coordinate,

$$a^{\top}H_{j}^{-1}b=\overset{n}{\underset{\mathcal{l}=1}{\sum}} \frac{a_{\mathcal{l}}^{*}b_{\mathcal{l}}^{*}}{1+\lambda_{j}d_{\mathcal{l}}}$$

This expression replaces covariance matrix inversion with weighted sums in the eigenspace.

**2.3.3 Phenotype, covariate and genotype calculations**

Rotate the expression vector, covariate matrix and SNP genotype vector:

$$y_{j}^{*}=Q^{\top}y_{j},X^{*}=Q^{\top}X,z_{jk}^{*}=Q^{\top}z_{jk}$$

The phenotype and covariate quantities are

$$y_{j}^{\top}H_{j}^{-1}y_{j}=\sum_{\mathcal{l}=1}^{n} \frac{(y_{\mathcal{l}j}^{*})^{2}}{1+\lambda_{j}d_{\mathcal{l}}}$$

$$(X^{\top}H_{j}^{-1}y_{j})_{t}=\sum_{\mathcal{l}=1}^{n} \frac{X_{\mathcal{l}t}^{*}y_{\mathcal{l}j}^{*}}{1+\lambda_{j}d_{\mathcal{l}}}$$

and

$$(X^{\top}H_{j}^{-1}X)_{t_{1}t_{2}}=\sum_{\mathcal{l}=1}^{n} \frac{X_{\mathcal{l}t_{1}}^{*}X_{\mathcal{l}t_{2}}^{*}}{1+\lambda_{j}d_{\mathcal{l}}}$$

For each *cis*-SNP,

$$z_{jk}^{\top}H_{j}^{-1}y_{j}=\sum_{\mathcal{l}=1}^{n} \frac{z_{\mathcal{l}jk}^{*}y_{\mathcal{l}j}^{*}}{1+\lambda_{j}d_{\mathcal{l}}}$$

$$(z_{jk}^{\top}H_{j}^{-1}X)_{t}=\sum_{\mathcal{l}=1}^{n} \frac{z_{\mathcal{l}jk}^{*}X_{\mathcal{l}t}^{*}}{1+\lambda_{j}d_{\mathcal{l}}}$$

and

$$z_{jk}^{\top}H_{j}^{-1}z_{jk}=\sum_{\mathcal{l}=1}^{n} \frac{(z_{\mathcal{l}jk}^{*})^{2}}{1+\lambda_{j}d_{\mathcal{l}}}$$

These quantities are substituted into the covariate adjustment formulas in Section 2.1 to obtain $r_{jk}^{\mathrm{LMM}}$.

**2.3.4 Cross product reuse and implementation**

For kinship models, the eigen decomposition of $K$ provides a common coordinate system for all genes analyzed with the same observations. The eigenvectors $Q$ and eigenvalues $d_{\mathcal{l}}$ can be computed once. Covariates and genotype vectors can also be rotated once and reused when their inputs remain unchanged. The dimensions and scope of reuse of the eigen decomposition components, rotated variables and weighted cross-products are summarized in **Supplementary Table 2**.

All *cis*-SNPs of a gene can be rotated together as $Z_{j}^{*}=Q^{\top}Z_{j}$. Their weighted inner products are then evaluated using matrix cross products and column weighted sums, without constructing the full covariance inverse. The current multi gene implementation reuses the eigen decomposition, while covariate and genotype rotations are recalculated within scan calls. These rotations can additionally be cached across compatible scans. However, the weights $1/(1+\lambda_{j}d_{\mathcal{l}})$ change with $\lambda_{j}$, so sharing rotated inputs does not eliminate gene specific weighted calculations.

By exploiting the eigen decomposition of the kinship matrix, the proposed algorithm reduces the computational complexity of each weighted inner product from $O(n^{2})$ to $O(n)$ after rotation into the eigenspace, where $n$ denotes the number of observations. The eigen decomposition can be reused across genes sharing the same kinship matrix, with only the diagonal weights updated according to the gene specific variance component ratio. For a fixed variance component ratio, this algebraic transformation yields the same LMM adjusted partial correlation as the full matrix calculation, without explicitly constructing the inverse covariance or projection matrices.

**2.4 Woodbury computation for low rank models**

For the low rank random effect model, $H_{j}=I_{n}+\lambda_{j}UU^{\top}$ where $U\in\mathbb{R}^{n\times r}$ is the random effect design matrix, $r\ll n$, and $\lambda_{j}$ denotes the estimated variance ratio held fixed during scanning. The Woodbury identity allows the required weighted inner products to be calculated without constructing the full $n\times n$ covariance matrix.

**2.4.1 Derivation of the inverse covariance**

Write

$$H_{j}=I_{n}+(\sqrt{\lambda_{j}}U)(\sqrt{\lambda_{j}}U)^{\top}$$

Applying the Woodbury identity gives

$$H_{j}^{-1}=I_{n}-\lambda_{j}U\left( I_{r}+\lambda_{j}U^{\top}U \right)^{-1}U^{\top}$$

The matrix requiring a solve is therefore $r\times r$, rather than $n\times n$. Since $U^{\top}U$ is positive semidefinite and $\lambda_{j}\geq0$, $I_{r}+\lambda_{j}U^{\top}U$ is positive definite. The expression also applies when $\lambda_{j}=0$, in which case $H_{j}^{-1}=I_{n}$.

For any two observation level vectors $a,b\in\mathbb{R}^{n}$,

$$\begin{aligned} a^{T}H_{j}^{-1}b&=a^{T}\left[ I_{n}-\lambda_{j}U\left( I_{r}+\lambda_{j}U^{T}U \right)^{-1}U^{T} \right]b \\ &=a^{T}b-\lambda_{j}\left( a^{T}U \right)\left( I_{r}+\lambda_{j}U^{T}U \right)^{-1}\left( U^{T}b \right) \end{aligned}$$

Thus, each weighted inner product consists of an ordinary inner product and a low rank correction.

**2.4.2 Phenotype and covariate calculations**

Applying this expression to the phenotype and covariates gives

$$y_{j}^{\top}H_{j}^{-1}y_{j}=y_{j}^{\top}y_{j}-\lambda_{j}(y_{j}^{\top}U)(I_{r}+\lambda_{j}U^{\top}U)^{-1}(U^{\top}y_{j})$$

$$X^{\top}H_{j}^{-1}y_{j}=X^{\top}y_{j}-\lambda_{j}(X^{\top}U)(I_{r}+\lambda_{j}U^{\top}U)^{-1}(U^{\top}y_{j})$$

and

$$X^{\top}H_{j}^{-1}X=X^{\top}X-\lambda_{j}(X^{\top}U)(I_{r}+\lambda_{j}U^{\top}U)^{-1}(U^{\top}X)$$

These quantities do not depend on the tested SNP and are computed once per gene scan.

**2.4.3 Genotype related calculations**

For *cis*-SNP $k$,

$$z_{jk}^{\top}H_{j}^{-1}y_{j}=z_{jk}^{\top}y_{j}-\lambda_{j}(z_{jk}^{\top}U)(I_{r}+\lambda_{j}U^{\top}U)^{-1}(U^{\top}y_{j})$$

$$z_{jk}^{\top}H_{j}^{-1}X=z_{jk}^{\top}X-\lambda_{j}(z_{jk}^{\top}U)(I_{r}+\lambda_{j}U^{\top}U)^{-1}(U^{\top}X)$$

and

$$z_{jk}^{\top}H_{j}^{-1}z_{jk}=z_{jk}^{\top}z_{jk}-\lambda_{j}(z_{jk}^{\top}U)(I_{r}+\lambda_{j}U^{\top}U)^{-1}(U^{\top}z_{jk})$$

The resulting weighted inner products are substituted into the covariate-adjustment formulas in Section 2.1 to calculate $r_{jk}^{\mathrm{LMM}}$.

**2.4.4 Cross product reuse and implementation**

For low rank random effects, the Woodbury formulation separates ordinary cross products that can be shared across genes from those specific to individual genes or SNP–gene pairs. The cross products $U^{T}U$, $X^{T}X$ and $X^{T}U$ can be computed once and reused across genes sharing the same observation set, row ordering and corresponding design matrices. Expression related cross products are computed separately for each gene and reused across its *cis*-SNPs. The dimensions and scope of reuse of these cross products are summarized in **Supplementary Table 3**.

Cross gene reuse requires identical observation sets, row ordering, and input matrices. Although $U^{\top}U$ can be shared, the matrix $I_{r}+\lambda_{j}U^{\top}U$ generally requires a gene-specific factorization because $\lambda_{j}$ varies across genes. For all *cis*-SNPs of gene $j$, let $Z_{j}=(z_{j1},\ldots,z_{jq_{j}})$. The implementation computes $U^{\top}Z_{j}$, $Z_{j}^{\top}X$, $Z_{j}^{\top}y_{j}$, and the genotype squared sums in batches. It solves linear systems involving $I_{r}+\lambda_{j}U^{\top}U$, rather than explicitly calculating its inverse, and obtains only the diagonal of $Z_{j}^{\top}H_{j}^{-1}Z_{j}$. The current scanner computes these cross products within each call; the table identifies quantities that can additionally be cached across compatible scans. For a fixed $\lambda_{j}$, the Woodbury calculation is algebraically equivalent to the full covariance calculation while avoiding storage and inversion of a dense observation level covariance matrix.

By exploiting the low rank covariance structure, the proposed algorithm reduces the dimension of the linear system from $n\times n$ to $r\times r$, where $r\ll n$. After precomputing $U^{T}U$, the computational complexity of the gene-specific matrix factorization is reduced from $O(n^{3})$ to $O(r^{3})$. Each weighted inner product can subsequently be evaluated in $O(nr+r^{2})$ time, compared with $O(n^{2})$ for direct multiplication by a dense inverse covariance matrix. For a fixed variance component ratio, this algebraic reduction yields the same LMM adjusted partial correlation as the full matrix calculation, without explicitly constructing the covariance or projection matrices.

**2.5 Sources of computational acceleration**

The framework accelerates LMM association scanning by estimating the covariance parameters once per gene, replacing repeated model fitting with weighted inner-product calculations, and exploiting the structure of the random effects.

**2.5.1 Estimating variance components once per gene**

A direct approach fits a mixed model and re-estimates its variance components for every SNP–gene pair^10,11^. If gene $j$ has $q_{j}$ *cis*-SNPs, this requires $q_{j}$ variance-component estimations. Our approach estimates $\lambda_{j}$ once under the null model and fixes it throughout the *cis*-SNP scan. Across $G$ genes, the number of variance component estimations is therefore reduced from $\sum_{j=1}^{G} q_{j}$ to $G$. This reuse removes repeated covariance-parameter estimation from the SNP-scanning stage.

**2.5.2 Replacing repeated model fitting with weighted inner products**

Once $\lambda_{j}$ is fixed, each SNP association is calculated from $z_{jk}^{\top}P_{j}y_{j},z_{jk}^{\top}P_{j}z_{jk},y_{j}^{\top}P_{j}y_{j}$. As described in Section 2.1, these quantities are obtained without constructing $P_{j}$. The covariate matrix $X^{\top}H_{j}^{-1}X$ is factorized once per gene, and its factorization is reused across all *cis*-SNPs. The phenotype quantity $y_{j}^{\top}P_{j}y_{j}$ is also computed once. Consequently, each additional SNP requires weighted inner products and a small linear system solve rather than a new mixed model fit. The resulting $r_{jk}^{\mathrm{LMM}}$ is directly converted into the SNP level test statistic.

**2.5.3 Exploiting the random effect structure**

The three covariance structures provide different computational shortcuts. For subject random intercepts, phenotype and covariate summaries are accumulated once per scan. SNP dependent calculations then operate on $m$ subjects instead of $n$ cells, avoiding genotype expansion and repeated cell-level calculations. For kinship models, the eigen decomposition of $K$ is reused across genes. Different values of $\lambda_{j}$ require only new diagonal weights, $\frac{1}{1+\lambda_{j}d_{\mathcal{l}}}$. This avoids repeated covariance inversion, although rotating the genotype matrices still has a computational cost. For low rank models, the required correction is calculated using $I_{r}+\lambda_{j}U^{\top}U$ rather than the full $n\times n$ covariance matrix. The reduction is particularly useful when $r\ll n$.

**2.5.4 Scanning *cis*-SNPs in batches**

For each gene, the *cis*-SNP vectors are organized as $Z_{j}=(z_{j1},\ldots,z_{jq_{j}})$. Matrix operations calculate the association numerators and genotype quadratic forms for the entire SNP block. Only the diagonal of $Z_{j}^{\top}P_{j}Z_{j}$ is required, so a full SNP-by-SNP matrix is not constructed. Batching reduces interpreted-loop overhead and uses efficient matrix multiplication routines. Compatible summaries and cross products can additionally be cached across genes, although weighted quantities must generally be updated when $\lambda_{j}$ changes.

Together, these strategies reduce repeated parameter estimation, reuse covariate calculations, and avoid unnecessary large matrix operations. The resulting speed improvement depends on the covariance structure, dataset dimensions, and implementation, and is quantified in the computational benchmarks.

**3 Gene level significance and eGene identification**

**3.1 Gene level association statistics**

For each gene $j=1,\ldots,G$, let $q_{j}$ denote the number of tested *cis*-SNPs. The gene level null hypothesis states that none of these variants is associated with expression after adjustment for the specified fixed effects and random effect covariance:

$$H_{0,j}:\gamma_{jk}=0 \text{for all }k=1,\ldots,q_{j}$$

The alternative hypothesis is that at least one *cis*-SNP has a nonzero association^12,13^. Using the LMM adjusted partial correlation defined in Section 1.3, we summarized the strongest association for gene $j$ as

$$T_{j}^{\mathrm{obs}}=\max_{1\leq k\leq q_{j}}\mid r_{jk}^{\mathrm{LMM}}\mid,r_{jk}^{\mathrm{LMM}}=\frac{z_{jk}^{\top}P_{j}y_{j}}{\sqrt{(z_{jk}^{\top}P_{j}z_{jk})(y_{j}^{\top}P_{j}y_{j})}}$$

The absolute value accommodates associations in either direction. The variant attaining the maximum was designated the lead *cis*-SNP, without implying that it was the causal variant.

The null distribution of $T_{j}^{\mathrm{obs}}$ depends on the number of tested variants and their dependence structure. Consequently, this maximum statistic was not interpreted directly as a gene *p* value. Nominal SNP *p* values were retained for reporting individual associations, whereas eGene identification used the background procedure described below.

**3.2 Permutation background construction**

For each gene $j$ and permutation $b=1,\ldots,B$, we generated a row permutation matrix $\Pi_{jb}$ and reassigned the genotype configurations across the permitted units. For subject random intercepts, permutations operated on subjects rather than individual cells. For kinship and low rank models, permutations operated on the corresponding observations. Thus,

$$z_{jk}^{(b)}=\{\begin{matrix} S\Pi_{jb}g_{jk} & \text{subject random intercepts}, \\ \Pi_{jb}z_{jk} & \text{kinship or low rank random effects} \end{matrix}$$

Within each gene and permutation, the same row reassignment was applied to all $q_{j}$ *cis*-SNPs. This retained the tested variant set, allele frequencies and original LD structure within the *cis* window^14,15^.

Expression $y_{j}$, covariates $X$, and the specified random effect structure were held fixed. The same fitted variance ratio $\lambda_{j}$ was used in the observed and background scans, so that $H_{j}$ and $P_{j}$ remained unchanged. The background association statistics were calculated as

$$r_{jk}^{\mathrm{LMM},(b)}=\frac{(z_{jk}^{(b)})^{\top}P_{j}y_{j}}{\sqrt{((z_{jk}^{(b)})^{\top}P_{j}z_{jk}^{(b)})(y_{j}^{\top}P_{j}y_{j})}},T_{j}^{\mathrm{perm},b}=\max_{1\leq k\leq q_{j}}\mid r_{jk}^{\mathrm{LMM},(b)}\mid$$

The resulting background matrix contained $G$ rows and $B$ columns. Permutation orders were sampled separately for each gene and iteration; a common reassignment across all genes was not required by the implementation. Unless otherwise specified, $B=20$. These permutations represent background scans of the same dataset, not independently simulated datasets.

**3.3 Exchangeability and covariance considerations**

Valid permutation backgrounds require the permitted genotype assignments to be exchangeable under the null hypothesis, conditional on the covariates and relevant dependence structure. Reassigning genotypes can disrupt an observed association but does not by itself establish that the resulting statistic follows the appropriate null distribution.

For subject random intercepts, the reassignment unit was the subject. However, unrestricted subject permutations may be inappropriate when genotype distributions differ with ancestry, relatedness or other relevant covariates. For kinship models, genotype reassignment changes the correspondence between the tested variants and the fixed relationship matrix $K$. Likewise, for low rank models, reassignment may alter relationships between genotypes and the factors represented by $U$. Including these structures in the association model does not automatically establish the validity of unrestricted permutations.

Where exchangeability strata were supplied, reassignments were restricted to those strata. Such restrictions must reflect the actual dependence structure; membership in the same family or batch alone does not establish that all members are interchangeable. Retaining the original LD structure does not generally retain the adjusted genotype inner products $Z_{j}^{\top}P_{j}Z_{j}$. The procedure described here uses genotype row permutations, not phenotype permutations or permutations of whitened residuals.

**3.4 Background based false discovery rate estimation**

For a candidate threshold $\tau$, the number of observed discoveries was

$$R(\tau)=\sum_{j=1}^{G} \mathbf{1}(T_{j}^{\mathrm{obs}}\geq\tau)$$

where $\mathbf{1}(\cdot)$ denotes the indicator function. The average number of background statistics exceeding the same threshold was

$$\hat{V}(\tau)=\frac{1}{B}\sum_{b=1}^{B} \sum_{j=1}^{G} \mathbf{1}(T_{j}^{perm,b}\geq\tau)$$

Counts were pooled across the $G$ genes included in the joint discovery analysis. The background count was used as an estimate of nonspecific discoveries at the corresponding threshold^13^.

We used the additive correction implemented in the original procedure:

$$\hat{\mathrm{FDR}}(\tau)=\frac{1+\hat{V}(\tau)}{max\{R(\tau),1\}}$$

The additive term prevents a zero estimate when no background statistic exceeds the threshold, while the denominator avoids division by zero. This estimator uses one plus the average background count, rather than adding one to the pooled count before division by $B$.

The procedure does not first calculate an empirical p value for each gene and subsequently apply the Benjamini–Hochberg procedure^16^. Its interpretation depends on whether the generated backgrounds adequately represent false discoveries. The additive correction alone does not establish a finite sample FDR guarantee.

**3.5 Threshold selection and gene level *q* values**

Candidate thresholds were the distinct observed statistics, $\mathcal{T}=unique\{T_{1}^{\mathrm{obs}},\ldots,T_{G}^{\mathrm{obs}}\}$. At the target level $\alpha$, we selected

$$\tau^{*}=min\{\tau\mathcal{\in T:}\hat{\mathrm{FDR}}(\tau)\leq\alpha\}$$

Genes satisfying $T_{j}^{\mathrm{obs}}\geq\tau^{*}$ were selected as eGenes. This chooses the largest discovery set among the evaluated thresholds meeting the estimated FDR criterion. If no threshold qualified, $\tau^{*}=\infty$ and no genes were selected. Genes with identical observed statistics were handled together.

Because the estimated FDR curve need not be monotonic, we defined the gene level *q* value as

$$q_{j}^{\mathrm{gene}}=\underset{\begin{aligned} \tau\mathcal{\in T} \\ \tau\leq T_{j}^{\mathrm{obs}} \end{aligned}}{min}\hat{\mathrm{FDR}}(\tau)$$

The restriction $\tau\leq T_{j}^{\mathrm{obs}}$ includes precisely the thresholds at which gene $j$ would be selected. For thresholds ordered from largest to smallest, these *q* values were obtained by taking cumulative minima from the smallest threshold toward the largest.

Thus, $q_{j}^{\mathrm{gene}}\leq\alpha$ is equivalent to selection by the threshold rule above. This quantity represents the smallest estimated FDR level at which the gene enters the discovery set, not the probability that the individual gene satisfies the null hypothesis. Throughout, $q_{j}$ denotes the number of *cis* SNPs, $p_{jk}$ denotes a nominal SNP *p* value, and $q_{j}^{\mathrm{gene}}$ denotes the background-based gene *q* value. The original implementation retains raw *q* estimates without truncation at one; this does not affect selection at $\alpha<1$.

4 Simulation studies

We evaluated LMM-eGene under three random effect structures: subject random intercepts, kinship effects, and low rank effects. The baseline configuration comprised 500 subjects, 1,000 genes, and 1,000 candidate *cis*-SNPs per gene. Three sample sizes were considered: 200, 500, and 1,000 subjects. Gene counts were varied between 500, 1,000, and 2,000, and candidate *cis*-SNP counts were varied between 500, 1,000, and 2,000 per gene. Each dimension was varied separately while the remaining dimensions were held at their baseline values. Because the three series shared the baseline configuration, they comprised seven distinct configurations.

For the subject random intercept setting, each donor contributed 50 cells, yielding 10,000, 25,000, or 50,000 cells. Kinship and low rank analyses used one observation per individual. Each configuration was evaluated under all three random effect structures. For each configuration and random effect structure, we independently generated an all-null dataset to assess SNP level calibration and a dataset containing genetic associations to evaluate eGene detection performance.

Gene expression was generated according to $y_{j}=X\beta_{j}+z_{jk}\gamma_{j}+u_{j}+\varepsilon_{j}$. For each candidate SNP, the allele frequency was sampled from $U(0.05,0.5)$, and genotype dosages were generated from $Binomial(2,f)$. In datasets containing genetic associations, each gene was designated causal with probability 0.10. One candidate *cis*-SNP was randomly selected for each causal gene and assigned an additive effect of 0.8. All genetic effects were zero in the all-null datasets.

All models included an intercept and two fixed covariates with coefficients of 0.25 and 0.15. The subject random intercept setting used one Bernoulli covariate with probability 0.5 and one standard normal covariate; the other settings used two standard normal covariates. In the subject random intercept setting, cells from the same donor shared their genotype and a gene specific donor intercept drawn from $N(0,{0.7}^{2})$. In the kinship setting, a standardized Gaussian background matrix with 800 columns was used to construct $K=MM^{\top}/800$, rescaled to have mean diagonal one, and random effects were generated from $N(0,{0.7}^{2}K)$. In the low rank setting, a standardized Gaussian matrix with 20 columns was divided by $\sqrt{20}$ to obtain $U$, and random effects were generated as $u_{j}=Ub_{j}$, with $b_{j}\sim N(0,{0.7}^{2}I_{20})$.

4.1 **Sensitivity of eGene discovery to the number of permutations**

We evaluated the sensitivity of eGene discovery to the number of permutations under three random effect structures: the subject random intercept, kinship effects, and low rank random effects. For each structure, we considered seven configurations that varied the number of subjects, genes, or candidate *cis*-SNPs per gene. We compared analyses using $B=1,2,5,10,20,50,100,200,$ and $500$ permutations with a reference analysis using $B=1,000$ permutations.

Let $S_{B}=\{j:q_{j}^{(B)}\leq0.05\}$ denote the set of eGenes selected with $B$ permutations. We used the Jaccard index, $J(B)$, to quantify agreement between the selected eGene sets and Spearman’s rank correlation, $\rho_{S}(B)$, to quantify agreement between gene-level *q* value rankings. The rank comparison included genes with valid *q* values in both analyses, with average ranks assigned to ties. The top and middle rows show these two measures, respectively, and the bottom row shows the observed false discovery proportion (FDP).

$$J\left( B \right)=\frac{\left| S_{B}\cap S_{1000} \right|}{\left| S_{B}\cup S_{1000} \right|},\quad\rho_{S}\left( B \right)=\mathrm{cor}\left[ \mathrm{rank}\left( \mathbf{q}^{\left( B \right)} \right),\mathrm{rank}\left( \mathbf{q}^{\left( 1000 \right)} \right) \right]$$

In the subject random intercept setting (**Supplementary Fig. 1a**), Jaccard indices ranged from 0.9795 to 0.9928 with a single permutation. At $B=10$, they increased to 0.9928–0.9994, and Spearman correlations ranged from 0.9981 to 0.9998. In the kinship setting (**Supplementary Fig. 1b**), the 200-subject configuration showed the lowest agreement with the reference, with a Jaccard index of 0.9486 at $B=1$. At $B=10$, Jaccard indices across the seven configurations ranged from 0.9856 to 0.9993, and Spearman correlations ranged from 0.9985 to 0.9999. In the low rank setting (**Supplementary Fig. 1c**), at $B=1$, the 500-gene configuration had the lowest agreement in selected eGene sets, whereas the 200-subject configuration had the lowest agreement in *q* value rankings. At $B=10$, Jaccard indices and Spearman correlations ranged from 0.9860 to 1.0000 and from 0.9969 to 0.9998, respectively.

Increasing $B$ generally improved agreement with the reference but did not consistently reduce FDP. For example, in the 200-subject kinship configuration, the selected eGene set became more similar to the reference as $B$ increased, but the FDP remained above 0.05 at $B=1,000$. Overall, 20 permutations closely reproduced the reference eGene sets and gene level *q* value rankings in most configurations, with further gains in agreement for some configurations at higher permutation counts.

4.2 **eGene detection performance across three random effect structures**

We evaluated the detection performance of LMM-eGene under three random effect structures, including subject-specific random intercepts, kinship effects and low rank random effects, across seven simulation configurations. At the baseline configuration of 500 subjects, 1,000 genes and 1,000 candidate *cis*-SNPs per gene, LMM-eGene achieved mean power of 99.996%, 97.351% and 99.238%, respectively (**Supplementary Fig. 2a–c**, top row).

Among the simulation parameters evaluated, the number of subjects had the greatest influence on detection power, particularly in the kinship setting. As the number of subjects increased from 200 to 1,000, power increased from 97.66% to 100% in the subject random intercept setting, from 64.49% to 99.96% in the kinship setting and from 83.12% to approximately 100% in the low rank setting. By contrast, increasing the number of candidate *cis*-SNPs per gene from 500 to 2,000 resulted in modest reductions in power, from 97.82% to 96.83% in the kinship setting and from 99.41% to 98.98% in the low rank setting, whereas power remained close to 100% in the subject random intercept setting. Varying the number of genes from 500 to 2,000 had little effect on detection power across the three settings.

Across all simulation configurations, the empirical false discovery rate (FDR) ranged from 2.80% to 4.14%, remaining below the nominal level of 5% (**Supplementary Fig. 2a–c**, middle row). At baseline, the empirical FDRs were 3.730%, 3.651% and 3.644% in the subject random-intercept, kinship and low rank settings, respectively. Even in the kinship setting with 200 subjects, where detection power was lowest, the empirical FDR remained approximately 3.1%.

We further assessed SNP-level calibration using the genomic-control factor $\lambda_{\mathrm{GC}}$ calculated from all-null simulations (**Supplementary Fig. 2a–c**, bottom row). Mean $\lambda_{\mathrm{GC}}$ values were close to unity across all configurations, indicating little systematic inflation or deflation near the centre of the null test-statistic distribution.

4.3 **SNP level type I error calibration across three random effect structures**

We evaluated the calibration of nominal SNP-level *P* values under the global null hypothesis across three random effect structures and seven simulation configurations. At a nominal significance threshold of 0.05, the mean type I error rates ranged from 4.98% to 5.04% across all configurations, indicating close agreement with the nominal level. At more stringent significance thresholds, differences in calibration emerged among the three random effect structures, particularly at smaller sample sizes.

In the subject random intercept setting (**Supplementary Fig. 3a**), the association tests became increasingly conservative as the significance threshold decreased. With 200 subjects, the ratio of observed to nominal type I error decreased from 0.996 at $\alpha=0.05$ to 0.777 at $\alpha={10}^{-4}$. Increasing the number of subjects improved calibration at $\alpha={10}^{-4}$, with the corresponding ratio increasing to 0.904 and 0.957 for 500 and 1,000 subjects, respectively.

In contrast, the kinship setting exhibited moderate inflation of type I error at stringent significance thresholds, particularly at smaller sample sizes (**Supplementary Fig. 3b**). With 200 subjects, the observed-to-nominal ratio increased from 1.007 at $\alpha=0.05$ to 1.123 at $\alpha={10}^{-4}$. This deviation was substantially reduced with increasing sample size, with ratios of 1.007 and 1.010 at $\alpha={10}^{-4}$ for 500 and 1,000 subjects, respectively.

The low rank random effect setting showed the most stable calibration across significance thresholds and simulation configurations (**Supplementary Fig. 3c**). The observed-to-nominal ratios ranged from 0.986 to 1.000, even at the most stringent significance threshold evaluated. Across all three settings, varying the number of genes or candidate *cis*-SNPs per gene had comparatively little effect on type I error calibration. Overall, LMM-eGene exhibited close agreement between observed and nominal type I error rates at conventional significance thresholds across the three random effect structures.

4.4 **Computational performance across three random effect structures**

We evaluated the computational performance of LMM-eGene across three random effect structures by independently varying the number of subjects, genes and candidate *cis*-SNPs per gene (**Supplementary Fig. 4a–c**). At the baseline configuration of 500 subjects, 1,000 genes and 1,000 candidate *cis*-SNPs per gene, the mean elapsed time per simulation repetition was 5.21, 8.53 and 5.10 min for the subject random intercept, kinship and low rank settings, respectively.

Increasing the number of subjects had the greatest impact on computational time in the kinship setting (**Supplementary Fig. 4a**). As the number of subjects increased from 200 to 1,000, mean runtime increased from 2.00 to 9.66 min in the subject random intercept setting, from 2.46 to 29.65 min in the kinship setting and from 2.11 to 9.22 min in the low rank setting. Doubling the number of subjects from 500 to 1,000 increased runtime by factors of 1.85, 3.48 and 1.81, respectively. The subject random intercept and low rank settings exhibited similar runtime trajectories, whereas computational time increased more rapidly with sample size in the kinship setting.

Increasing the number of genes from 500 to 2,000 increased mean runtime from 2.41 to 8.96 min, from 4.25 to 19.05 min and from 2.31 to 10.37 min in the subject random intercept, kinship and low rank settings, respectively (**Supplementary Fig. 4b**). Similarly, increasing the number of candidate *cis*-SNPs per gene from 500 to 2,000 increased mean runtime from 3.02 to 11.27 min, from 5.20 to 17.21 min and from 2.93 to 9.10 min, respectively (**Supplementary Fig. 4c**).

Overall, computational time increased approximately proportionally with the number of genes and candidate *cis*-SNPs per gene within the evaluated ranges. By contrast, the relationship between computational time and sample size depended more strongly on the random effect structure, with the kinship setting exhibiting the greatest sensitivity to increasing sample size. All reported runtimes represent the elapsed time for a complete simulation repetition, including data generation, association testing, background permutations and performance evaluation.

**5 Comparison of LMM-eGene and FastQTL across sample sizes**

We further compared the performance of LMM-eGene and FastQTL^14^ across 15 simulation configurations representing the five smaller sample sizes in each of the three random effect settings (**Supplementary Figs. 5–9**). These analyses complement the results obtained at the largest sample size in each setting presented in **Fig. 2c, d** of the main text. Each configuration comprised 6,000 genes, including 5,400 null genes and 600 true eGenes, with 200 eGenes assigned to each of the weak, moderate and strong genetic effect groups.

To compare detection power at matched false positive counts, we independently determined the significance threshold for each method that yielded five false positives among the 5,400 null genes. We then compared the numbers of true eGenes detected within each genetic effect group (**Supplementary Figs. 5a–9a**). LMM-eGene identified truer eGenes in total than FastQTL across all 15 configurations. The improvement in detection was particularly pronounced for genes with moderate genetic effects under the subject random intercept and low rank settings. In the low rank setting with 5,000 individuals, LMM-eGene identified 153 of the 200 eGenes with moderate effects, compared with 18 identified by FastQTL, corresponding to detection power of 76.5% and 9.0%, respectively (**Supplementary Fig. 9a**). For genes with strong genetic effects, the corresponding numbers were 200 and 196, respectively.

We further evaluated the ability of the two methods to distinguish true eGenes from null genes using receiver operating characteristic (ROC) curves based on all 6,000 tested genes (**Supplementary Figs. 5b–9b**). Genes were ranked by the observed gene level association statistic for LMM-eGene and the beta approximated gene level *P* value for FastQTL^14^. LMM-eGene achieved a higher area under the ROC curve (AUC) than FastQTL across all 15 configurations. The differences in AUC ranged from 0.039 to 0.140 in the subject random-intercept setting, from 0.009 to 0.019 in the kinship setting and from 0.102 to 0.130 in the low-rank setting. The improvement in discrimination was consistently more pronounced in the low-rank setting than in the kinship setting.

We also assessed the concordance of nominal lead *cis*-SNP association signals between the two methods by calculating Pearson correlations between the −log₁₀(*P*) across all 6,000 genes. Results were matched by gene, with each method independently selecting its lead *cis*-SNP. In the low rank setting, the correlation increased from 0.304 with 1,000 individuals to 0.907 with 5,000 individuals (**Supplementary Figs. 5c and 9c**), indicating greater concordance between the two methods as sample size increased.

Overall, LMM-eGene exhibited higher detection power at matched false positive counts and greater discrimination between true eGenes and null genes across all 15 simulation configurations. Together with the results at the largest sample sizes presented in the main text, these findings demonstrate consistent improvements in detection performance across the evaluated sample sizes and random effect structures.

**Supplementary figures and tables**

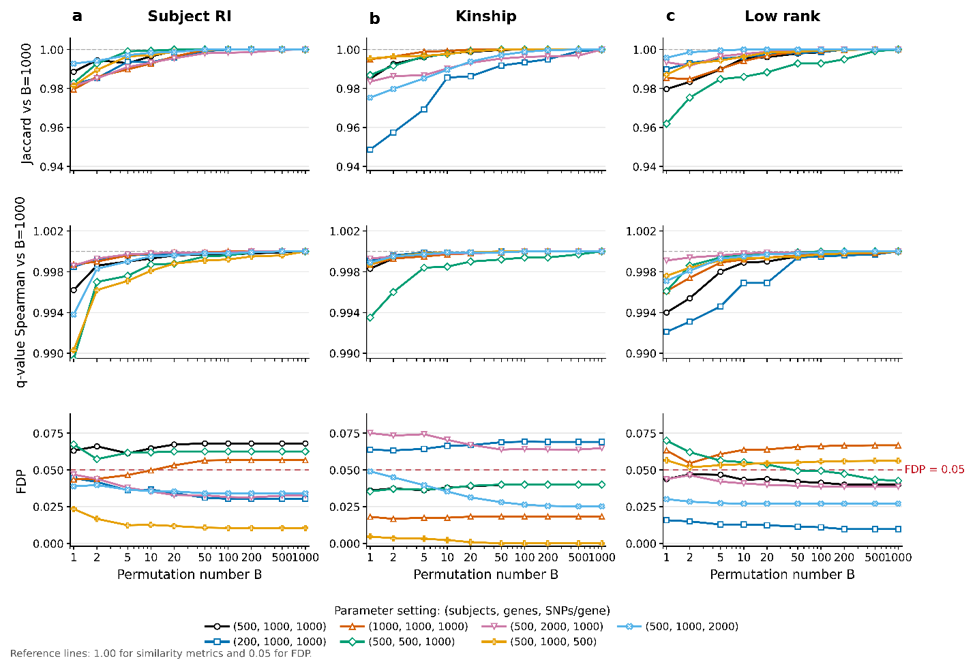

**Supplementary Fig. 1: Sensitivity of LMM-eGene identification to the number of permutations under three random effect structures.**

**a–c**, Permutation sensitivity analyses under the subject random intercept (a), kinship (b) and low rank random effect (c) settings. Seven simulation configurations were evaluated by varying the number of subjects, genes and candidate *cis*-SNPs per gene. The number of permutations (*B*) ranged from 1 to 1,000, with *B* = 1,000 serving as the reference. The top row shows the Jaccard index measuring agreement between the sets of eGenes identified at each permutation number and the reference. The middle row shows the Spearman correlation between gene level *q* values obtained at each permutation number and those obtained from the reference analysis. The bottom row shows the observed false discovery proportion (FDP) at a gene level *q* value threshold of 0.05.

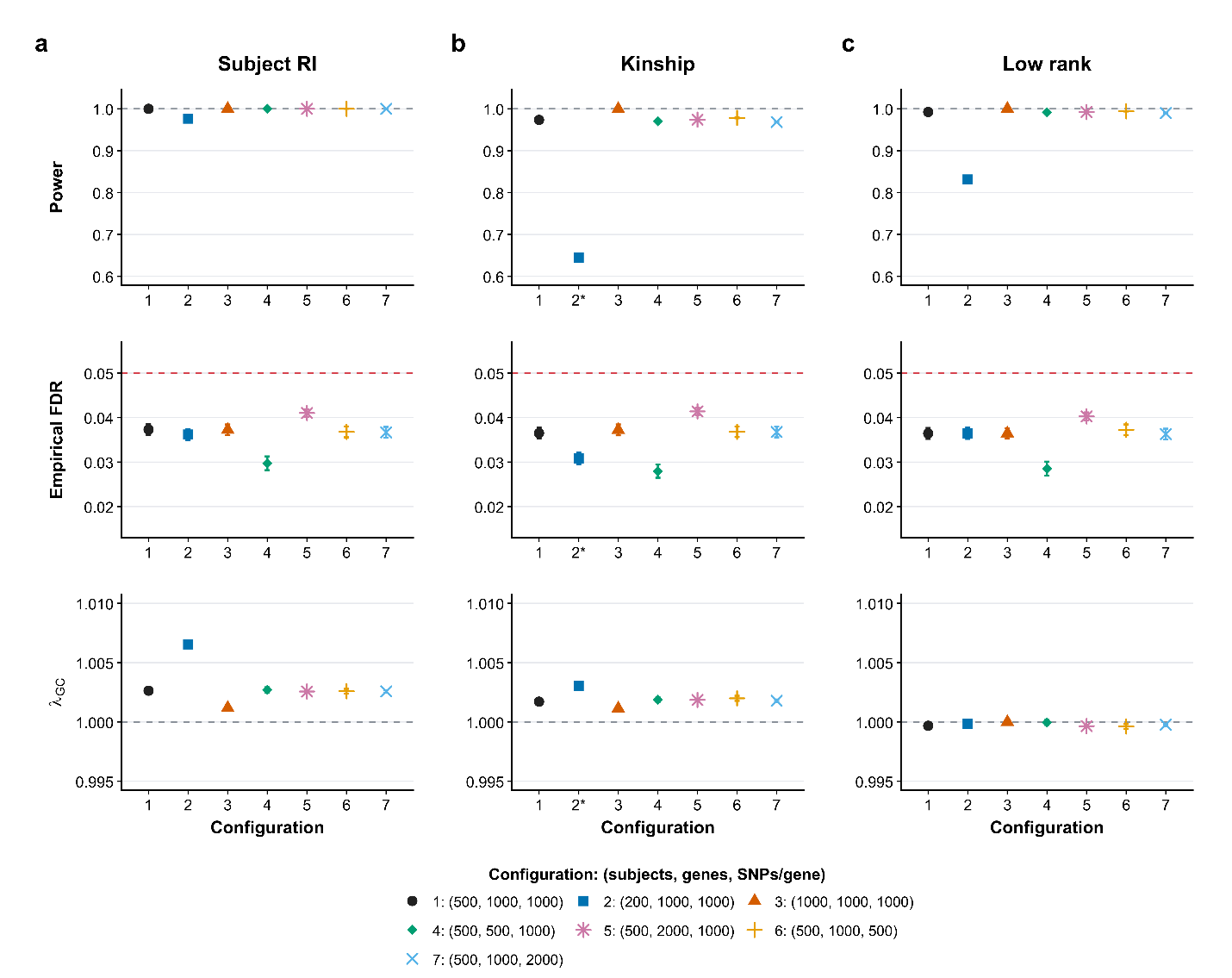

**Supplementary Fig. 2: eGene detection performance and null calibration of LMM-eGene across three random effect structures.**

a, Subject random intercepts. b, Kinship effects. c, Low-rank random effects. The top, middle and bottom rows show eGene detection power, empirical FDR (mean false discovery proportion across repetitions) and the genomic control factor $\lambda_{\mathrm{GC}}$ from all-null SNP tests, respectively. Symbols denote the seven configurations listed in the legend. Points represent means across independent simulations, and error bars show approximate 95% Monte Carlo confidence intervals. Dashed lines mark power of 1, an FDR of 0.05 and $\lambda_{\mathrm{GC}}$ of 1. Gene discovery used 20 genotype permutations per gene.

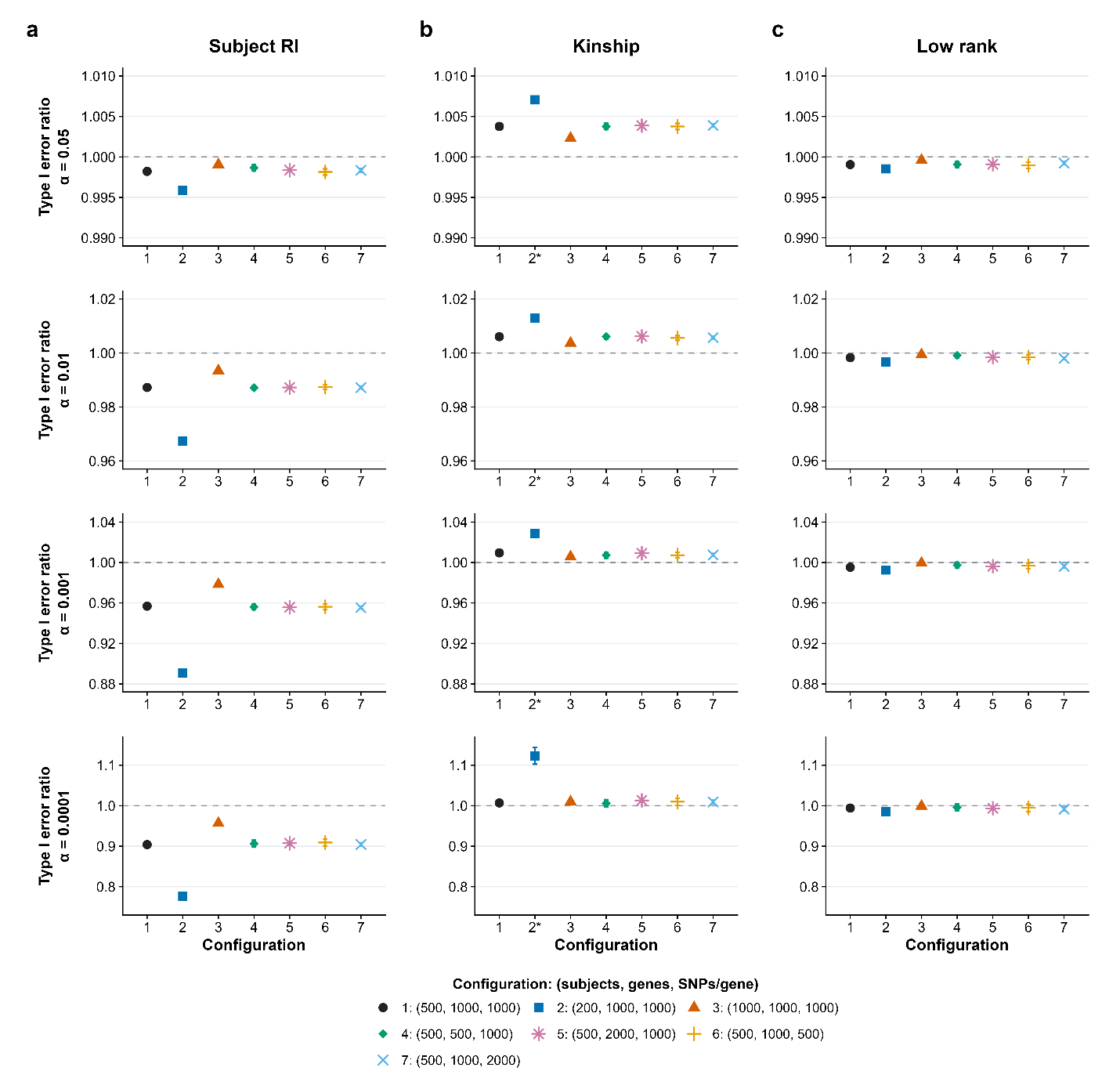

**Supplementary Fig. 3: Calibration of SNP level type I error rates across three random effect structures.**

**a–c**, SNP level type I error calibration under the subject random intercept (a), kinship (b) and low rank random effect (c) settings. From top to bottom, the four rows show the ratios of observed to nominal type I error rates at significance thresholds of $\alpha=0.05$, $0.01$, $0.001$ and $0.0001$, respectively. The observed type I error rate was calculated as the proportion of valid SNP level association tests with nominal *P* values below the specified significance threshold under the global null hypothesis. Different colours and symbols represent seven simulation configurations, with the three numbers in parentheses indicating the number of subjects, genes and candidate *cis*-SNPs per gene, respectively.

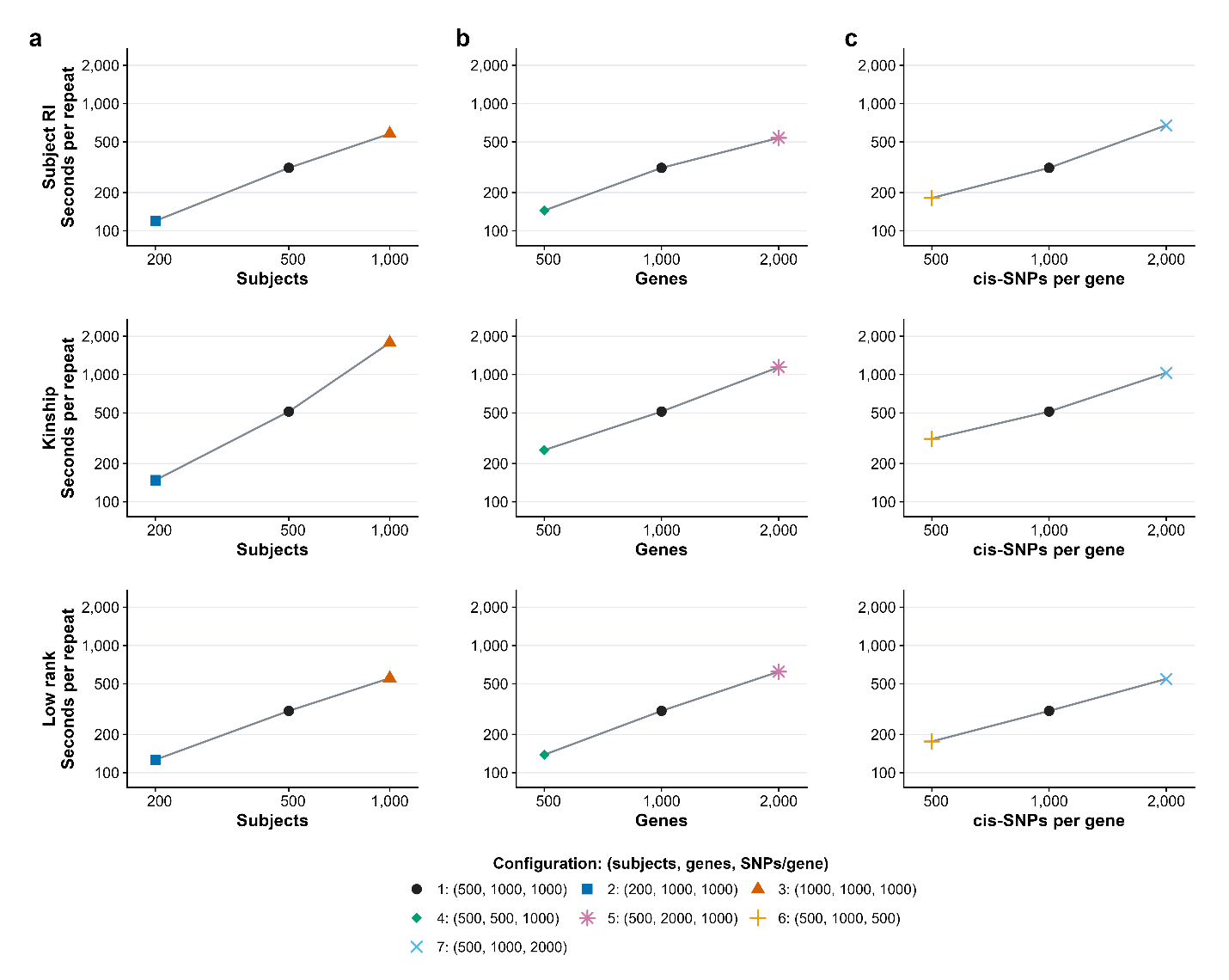

**Supplementary Fig. 4: Computational performance of LMM-eGene across three random effect structures.**

**a–c**, Mean elapsed time per simulation repetition as a function of the number of subjects (**a**), genes (**b**) and candidate *cis*-SNPs per gene (**c**). From top to bottom, the three rows correspond to the subject random intercept, kinship and low rank random effect settings, respectively. Each parameter was varied independently while the remaining parameters were held at their baseline values of 500 subjects, 1,000 genes and 1,000 candidate *cis*-SNPs per gene. Different colours and symbols represent the seven simulation configurations, with the three numbers in parentheses indicating the number of subjects, genes and candidate *cis*-SNPs per gene, respectively.

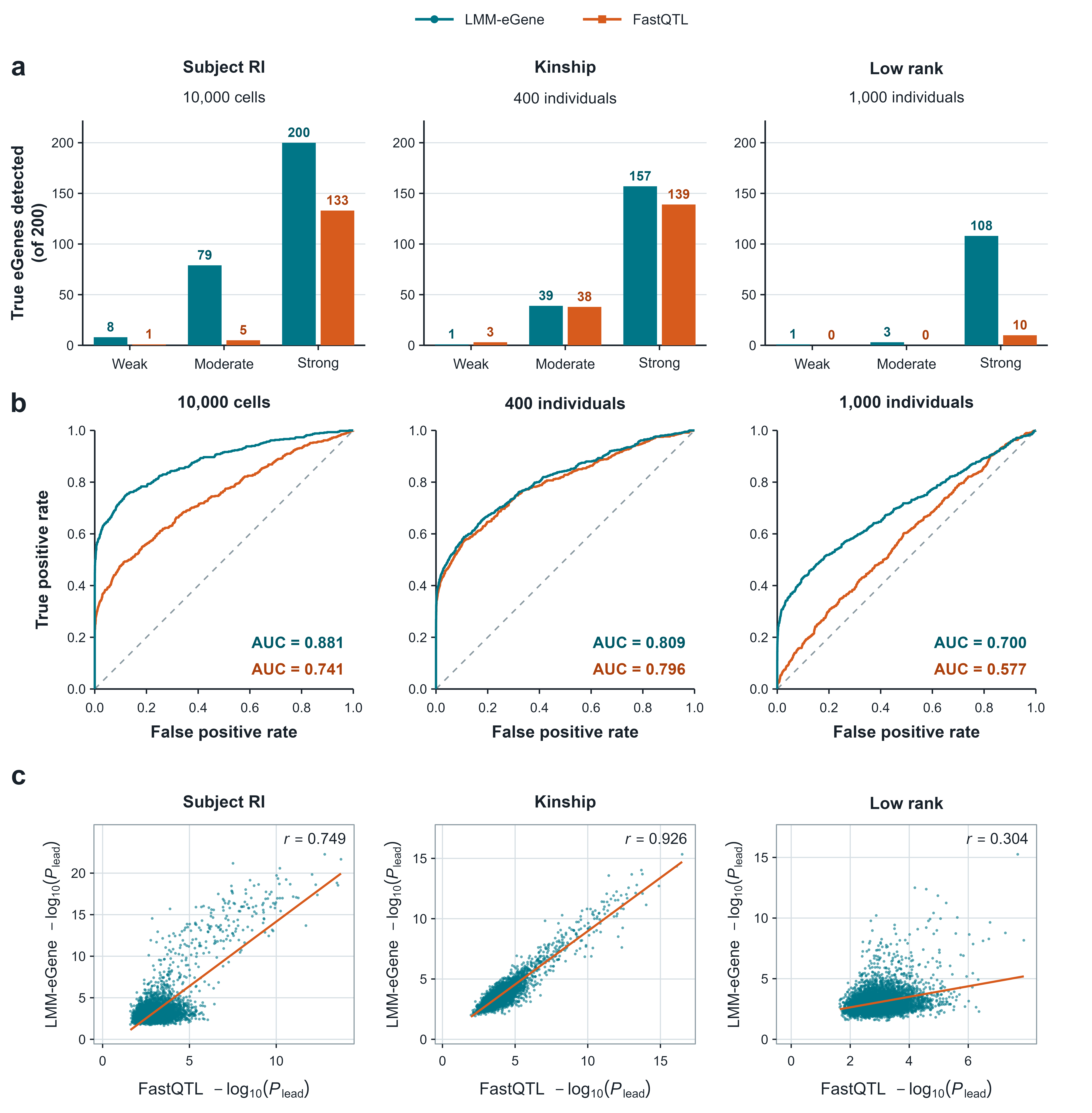

**Supplementary Fig. 5: LMM-eGene and FastQTL performance across three random effect structures.**

**a, Detection.** True eGenes detected per effect group (200 per group) at five false positives overall. **b, Discrimination.** ROC curves for 600 true eGenes and 5,400 null genes. Dashed lines indicate chance performance. **c, Concordance.** Each point pairs the two methods’ −log₁₀-transformed nominal lead SNP *P* values for one gene. Orange lines show linear fits; *r* denotes Pearson correlation.

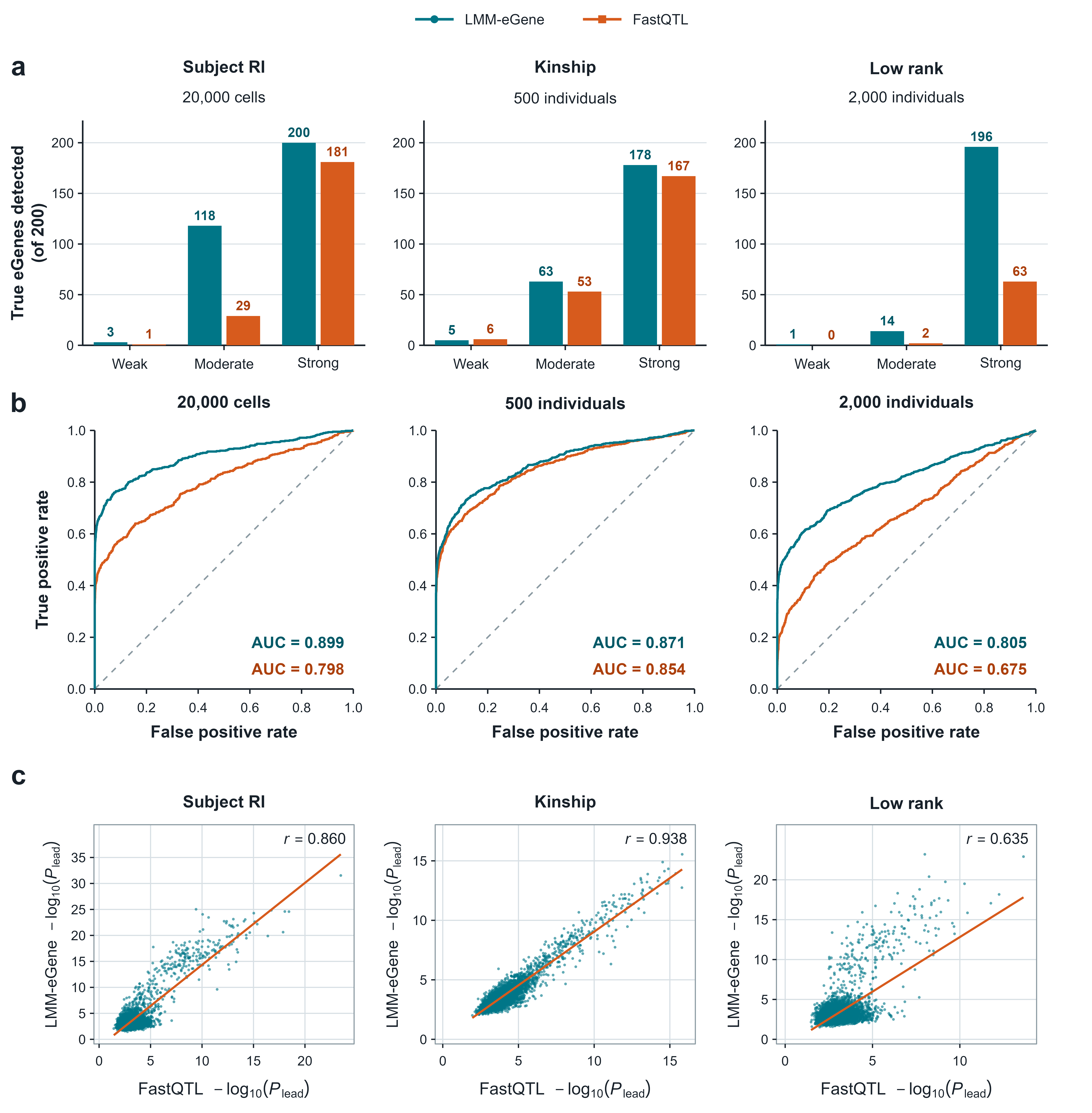

**Supplementary Fig. 6: LMM-eGene and FastQTL performance across three random effect structures.**

**a, Detection.** True eGenes detected per effect group (200 per group) at five false positives overall. **b, Discrimination.** ROC curves for 600 true eGenes and 5,400 null genes. Dashed lines indicate chance performance. **c, Concordance.** Each point pairs the two methods’ −log₁₀-transformed nominal lead SNP *P* values for one gene. Orange lines show linear fits; *r* denotes Pearson correlation.

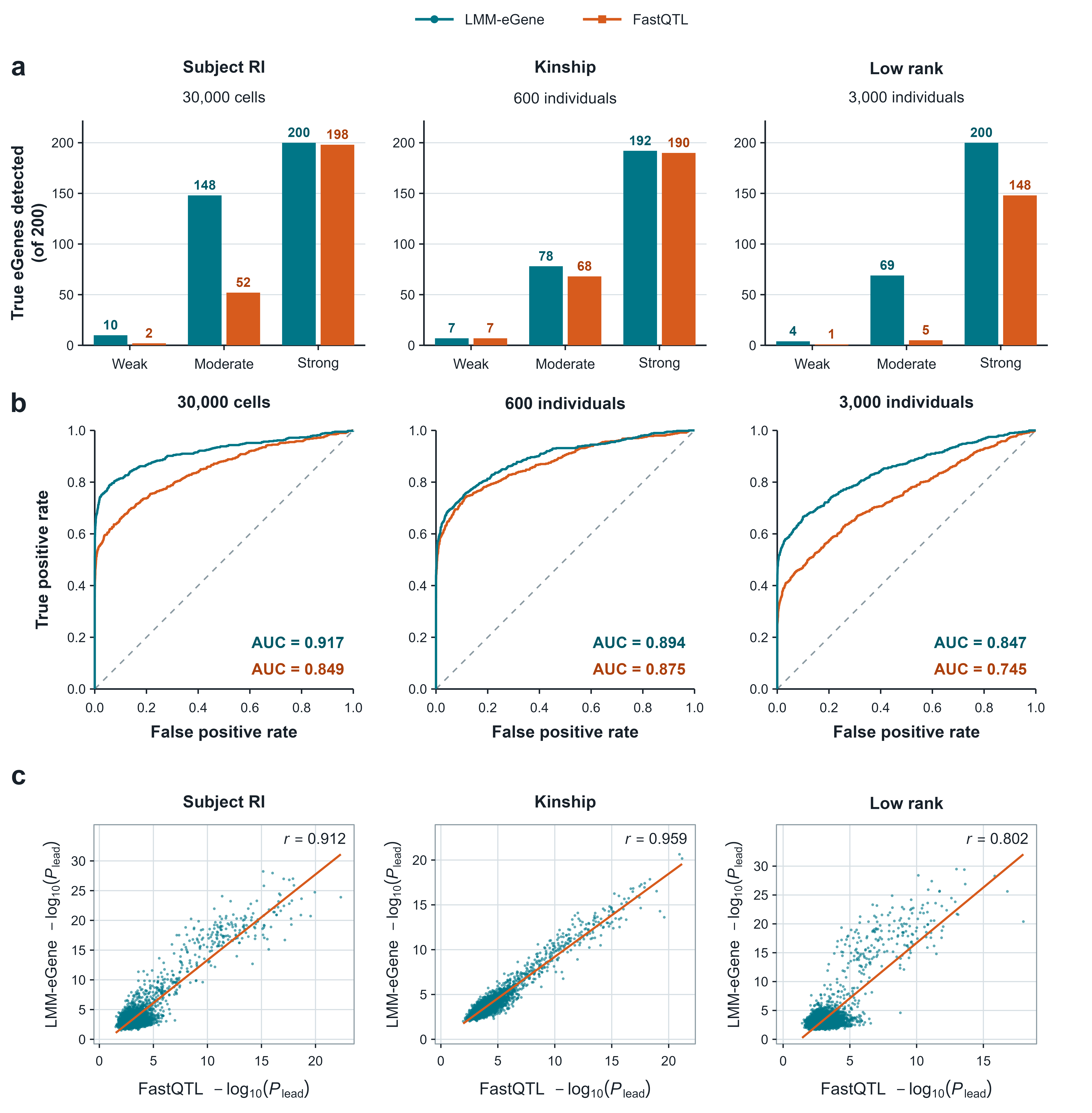

**Supplementary Fig. 7: LMM-eGene and FastQTL performance across three random effect structures.**

**a, Detection.** True eGenes detected per effect group (200 per group) at five false positives overall. **b, Discrimination.** ROC curves for 600 true eGenes and 5,400 null genes. Dashed lines indicate chance performance. **c, Concordance.** Each point pairs the two methods’ −log₁₀-transformed nominal lead SNP *P* values for one gene. Orange lines show linear fits; *r* denotes Pearson correlation.

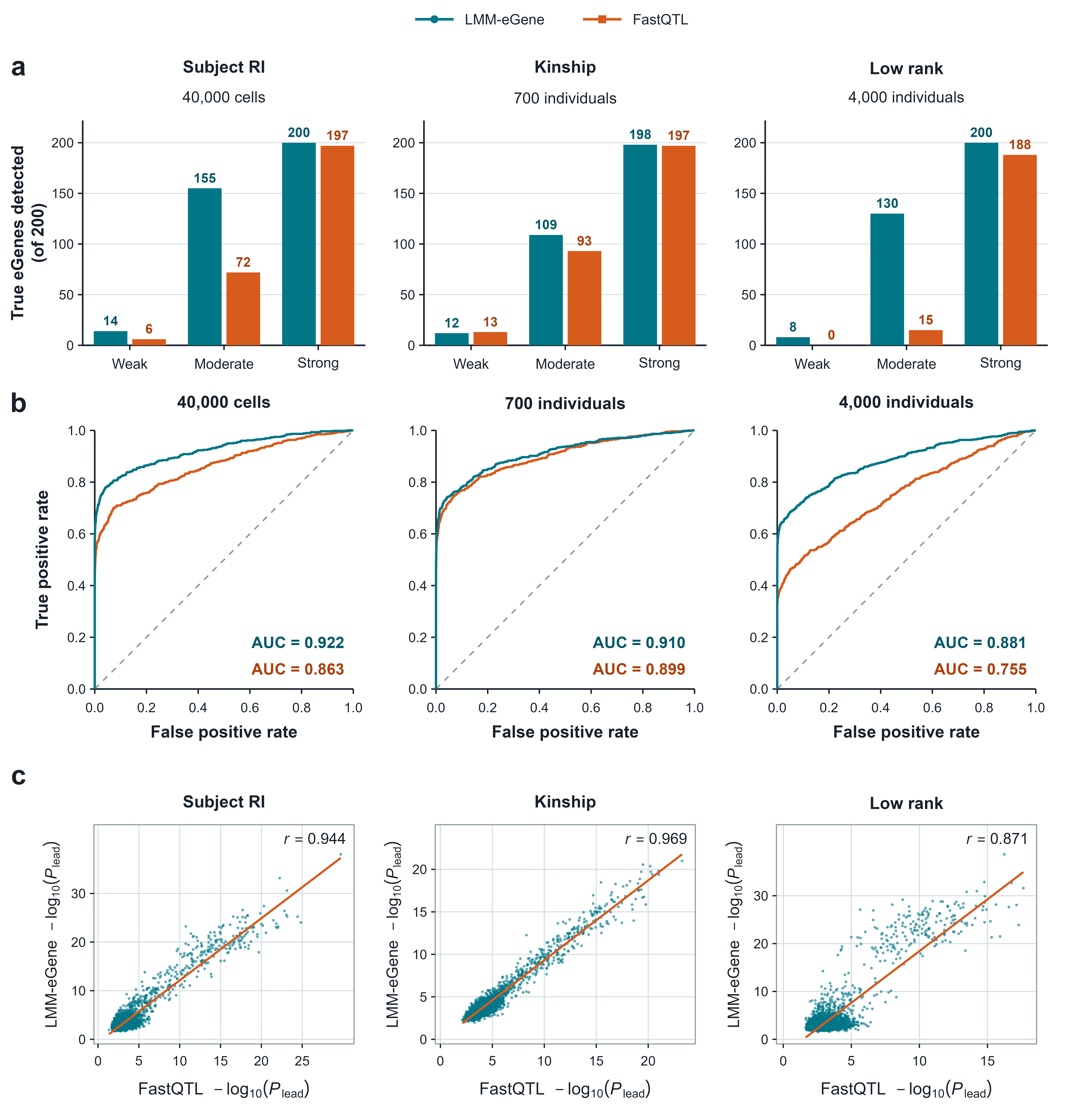

**Supplementary Fig. 8: LMM-eGene and FastQTL performance across three random effect structures.**

**a, Detection.** True eGenes detected per effect group (200 per group) at five false positives overall. **b, Discrimination.** ROC curves for 600 true eGenes and 5,400 null genes. Dashed lines indicate chance performance. **c, Concordance.** Each point pairs the two methods’ −log₁₀-transformed nominal lead SNP *P* values for one gene. Orange lines show linear fits; *r* denotes Pearson correlation.

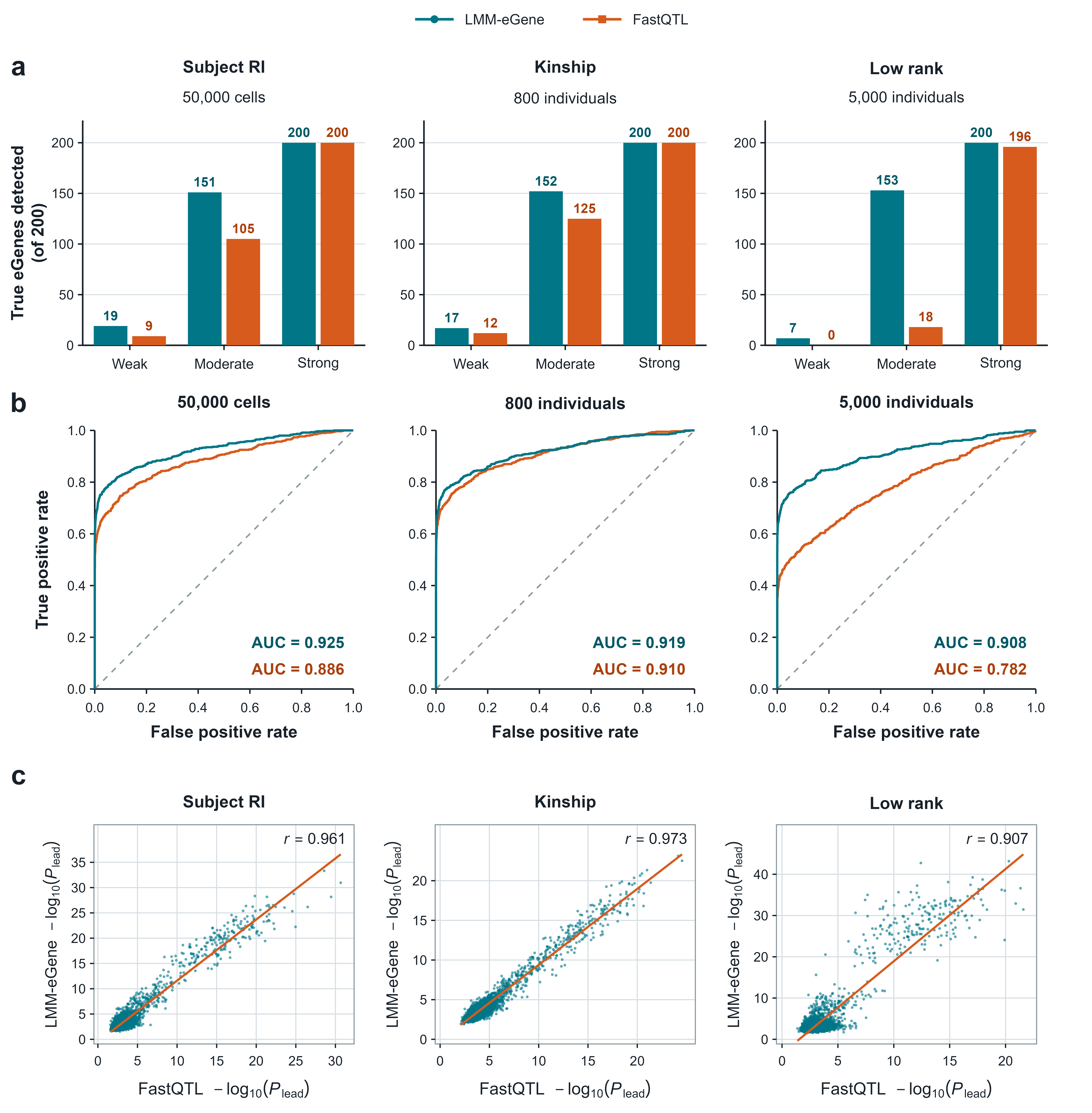

**Supplementary Fig. 9: LMM-eGene and FastQTL performance across three random effect structures.**

**a, Detection.** True eGenes detected per effect group (200 per group) at five false positives overall. **b, Discrimination.** ROC curves for 600 true eGenes and 5,400 null genes. Dashed lines indicate chance performance. **c, Concordance.** Each point pairs the two methods’ −log₁₀-transformed nominal lead SNP *P* values for one gene. Orange lines show linear fits; *r* denotes Pearson correlation.

**Supplementary Table 1: Dimensions and reuse of summary statistics and weighted cross products in the subject random intercept model.**

| Quantity | Dimension | Scope of reuse |
| --- | --- | --- |
| Subject counts $n_{i}$ | $m$ values | Across genes sharing subject membership |
| $S^{T}X$ | $m\times p$ | Across genes sharing $S$ and $X$ |
| $X^{T}X$ | $p\times p$ | Across genes sharing $X$ |
| $S^{T}y_{j}$ | $m\times1$ | Within the scan of gene $j$ |
| $X^{T}y_{j}$ | $p\times1$ | Within the scan of gene $j$ |
| $y_{j}^{T}y_{j}$ | Scalar | Within the scan of gene $j$ |
| $g_{jk}$ and its element-wise squares | $m$ values each | Across genes sharing the same subject level genotype vector |
| $1/\left( 1+\lambda_{j}n_{i} \right)$ | $m$ weights | Within the scan of gene $j$ |
| $z_{jk}^{T}H_{j}^{-1}y_{j}$ | Scalar | Specific to the SNP–gene pair |
| $z_{jk}^{T}H_{j}^{-1}X$ | $1\times p$ | Across scans sharing the genotype, covariates, subject membership, and $\lambda_{j}$ |
| $z_{jk}^{T}H_{j}^{-1}z_{jk}$ | Scalar | Across scans sharing the genotype, subject membership, and $\lambda_{j}$ |

**Supplementary Table 2: Dimensions and reuse of eigen decomposition components, rotated variables and weighted cross products in the kinship model.**

| Quantity | Dimension | Scope of reuse |
| --- | --- | --- |
| Eigenvectors $Q$ | $n \times n$ | Across genes sharing $K$ and the observation set |
| Eigenvalues $d_{\mathcal{l}}$ | $n$ values | Across genes sharing $K$ and the observation set |
| $X^{*}=Q^{\top}X$ | $n \times p$ | Across genes sharing $Q$ and *X* |
| $z_{jk}^{*}=Q^{\top}z_{jk}$ | $n \times1$ | Across genes sharing $Q$ and the same genotype vector |
| $y_{j}^{*}=Q^{\top}y_{j}$ | $n \times1$ | Within the scan of gene $j$ |
| $1/(1+\lambda_{j}d_{\mathcal{l}})$ | $n$ weights | Within the scan of gene $j$ |
| $X^{\top}H_{j}^{-1}X$ | $p \times p$ | Within the scan of gene $j$ |
| $X^{\top}H_{j}^{-1}y_{j}$ | $p \times1$ | Within the scan of gene $j$ |
| $y_{j}^{\top}H_{j}^{-1}y_{j}$ | Scalar | Within the scan of gene $j$ |
| $z_{jk}^{\top}H_{j}^{-1}y_{j}$ | Scalar | Specific to the SNP–gene pair |
| $z_{jk}^{\top}H_{j}^{-1}X$ | $1 \times p$ | Across scans sharing the rotated genotype, covariates, and $\lambda_{j}$ |
| $z_{jk}^{\top}H_{j}^{-1}z_{jk}$ | Scalar | Across scans sharing the rotated genotype and $\lambda_{j}$ |

**Supplementary Table 3: Dimensions and reuse of cross products and intermediate quantities in the low rank random effects model.**

| Quantity | Dimension | Scope of reuse |
| --- | --- | --- |
| $U^{T}U$ | $r\times r$ | Across genes sharing *U* |
| $X^{T}X$ | $p\times p$ | Across genes sharing *X* |
| $X^{T}U$ | $p\times r$ | Across genes sharing *X* and *U* |
| $X^{T}y_{j}$ | $p\times1$ | Within the scan of gene *j* |
| $U^{T}y_{j}$ | $r\times1$ | Within the scan of gene *j* |
| $y_{j}^{T}y_{j}$ | Scalar | Within the scan of gene *j* |
| $z_{jk}^{T}y_{j}$ | Scalar | Specific to the SNP–gene pair |
| $z_{jk}^{T}X$ | $1\times p$ | Across genes sharing the genotype and covariates |
| $z_{jk}^{T}U$ | $1\times r$ | Across genes sharing the genotype and random effect design |
| $z_{jk}^{T}z_{jk}$ | Scalar | Across genes sharing the genotype vector |
